# SCEP: a novel small protein that influences *Toxoplasma gondii* encystment *in vitro* and *in vivo*

**DOI:** 10.64898/2026.12.17.774850

**Authors:** Sambamurthy Chandrasekaran, Shinhye Chloe Park, Ruhi Painaik, Joshua A. Kochanowsky, Christopher A. Hunter, Anita A. Koshy

## Abstract

*Toxoplasma gondii* is an intracellular parasite that establishes a long term, latent infection in the central nervous system (CNS). A key part of persistence is the ability of *T. gondii* to convert from rapidly replicating tachyzoites to slow replicating bradyzoites that form tissue cysts that persist in long lived cells such as neurons. To identify parasite genes that promote encystment, we compared transcriptional profiles between two genetically distinct *T. gondii* strains, a type II (Pruginaud, PRU) and a type III (CEP) strain, that have differing propensities to encyst *in vivo* and in primary neurons. Bulk RNA sequencing of murine neurons infected with these parasites identified over 1000 differentially expressed genes. Forty-seven of these genes were also upregulated in a dataset of type II (Pru) parasites induced to encyst by alkaline stress and predicted to be dispensable for tachyzoites. The most upregulated of these 47 genes (*TGME49_207210*) encodes for a 110 amino acid (aa) protein designated as <u>s</u>mall <u>c</u>yst <u>e</u>nhancing <u>p</u>rotein (*scep*/SCEP). Genetic deletion of *scep* in a type II background did not affect tachyzoite replication or plaque formation but reduced *in vitro* cyst formation by ∼50% in murine and human neurons with rescue in a complemented line. In mice, *scep*-deficient parasites reached the brain at levels comparable to wild-type parasites but formed smaller cysts that did not persist as well as WT cysts. These findings identify *scep* as a bradyzoite specific gene that facilitates encystment *in vitro* and *in vivo*.

**IMPORTANCE:** *Toxoplasma gondii* is an intracellular parasite that chronically infects the central nervous system (CNS) of its hosts. Establishment of this persistent CNS infection depends upon parasites switching into a slow growing form that makes cysts within long-lived host cells like neurons. Although several parasite factors have been implicated in cyst development, the molecular determinants that promote encystment and support cyst persistence remain incompletely understood. Using a bioinformatic approach, we identified a parasite gene that encodes for a 110 amino acid protein that we named SCEP as potentially being important for encystment. Parasites that lack SCEP form fewer cysts *in vitro* and smaller, less persistent cysts *in vivo*, while showing no defect in dissemination to the CNS. Collectively, this work establishes SCEP as playing an important role in encystment and lays the foundation for future studies to understand how this novel, parasite-specific protein functions.

## Introduction

A select group of microbes that include viruses, bacteria, and parasites establish a chronic infection by switching to a quiescent or latent phase in specific cell types. These quiescent stages often elude the host immune response and pharmacologic agents, which enables opportunistic reactivation when host immunity wanes. One such microbe is *Toxoplasma gondii*, an intracellular protozoan parasite with a broad intermediate host range that includes humans and rodents. In hosts with intact immune responses, *T. gondii* establishes a long-term, persistent infection by switching from a fast-growing tachyzoite to a slow growing, encysted bradyzoite stage. In rodent models, tachyzoites are found in many host cell types, while encysted bradyzoites are commonly found in neurons in the CNS and myocytes in skeletal and cardiac muscle (1–5) and are host protective (6). The persistence of encysted bradyzoites enables transmission between intermediate hosts and reactivation leading to encephalitis in the setting of acquired immune deficiencies (e.g., HIV/AIDS). *In vitro*, multiple metabolic and physiologic stressors (7) can induce encystment in cells that do not promote encystment at baseline (8), while primary neurons and myotube cultures induce spontaneous encystment (9–15). While recent work determined that two nucleic acid binding proteins, *BFD1* and *BFD2*/*ROCY1*, drive the bradyzoite transcriptional program (16–18), other work suggests that initiating or terminating the BFD1/2 program includes layers of control (19), that bradyzoites are a heterogeneous population (20–23), that the cyst wall is dynamic (24), and that alternative pathways to encystment may exist (25). Collectively, this body of work suggests that much remains to be understood about the bradyzoite stage and encystment.

To identify other genes involved in the bradyzoite stage and encystment, we took advantage of two genetically distinct *T. gondii* strains (Prugniaud, type II and CEP, type III) that show different propensities to encyst *in vivo* (26). After confirming that these strains also show differences in encystment *in vitro*, we transcriptionally profiled neurons infected with them, which identified over 1000 *T. gondii* genes that showed a ≥ 2-fold change in type II versus type III parasites. Using prior work in combination with this new dataset, we identified *TGME49_207210* as a potential regulator of encystment. Consistent with playing a conserved role in encystment, it*s* only orthologs are in other tissue cyst forming Apicomplexa. As *TGME49_207210* is predicted to code for a small protein (110 aa) that lacks definitive homology to known proteins, we named the gene <u>s</u>mall <u>c</u>yst <u>e</u>nhancing <u>p</u>rotein (*scep*/SCEP). To determine the role of *scep* in encystment, we generated *scep* knockout and complemented strains in a type II background (IIΔ*scep,* IIΔ*scep*::SCEP). With these strains, we confirmed that *scep* is dispensable for the tachyzoite stage and is important for achieving full encystment in human and murine neurons *in vitro*. *In vivo*, IIΔ*scep* parasites caused a similar acute infection as WT_II_ parasites with similar numbers of parasites reaching the CNS at 3 weeks post infection (wpi). However, IIΔ*scep* infected mice had smaller CNS cysts than WT_II_ infected mice. By 8 wpi, these differences were more exaggerated. In summary, these data suggest that SCEP plays a role in enabling full encystment and persistence *in vitro* and *in vivo*.

## Results

### Type II (PRU) parasites encyst more efficiently than type III (CEP)

Initiation of the BFD1-driven bradyzoite program causes the differential expression of over a thousand genes (18), leading to a question of how to prioritize these genes for follow up analysis. As prior work has shown that *T. gondii* strains can have differences in the propensity to encyst (27), we hypothesized that we could identify high priority downstream genes by comparing two strains with different encystment propensities. To develop this model, we first defined the *in vitro* encystment kinetics of two strains—type II (PRU) strain and type III strain (CEP)—which were noted to have differences in encystment *in vivo* and *in vitro* (26, 12). To better define these differences, we infected human foreskin fibroblasts (HFFs) with WT_II_ and WT_III_ parasites and induced encystment with high pH (pH 8.2) and ambient CO_2_. We then fixed and stained cultures with a polyclonal antibody that stains all parasites and with *Dolichos biflorus* agglutinin (DBA) which identifies cysts by binding to sugar moieties in the cyst wall (28, 29) (**Fig 1A**). We used a previously described automated imaging pipeline to quantify the percentage of parasitophorous vacuoles (PVs) that were cysts (DBA^+^) (12). By 2 days post infection (dpi), ∼80% of WT_II_ parasites were DBA^+^ and this high level of encystment was maintained for the rest of the time course (**Fig 1B**). In contrast, WT_III_ parasites showed significantly lower rates of encystment (30-50%) at 2, 4, and 6 dpi (**Fig 1B**). We also tracked the accumulation of the total number of PVs over time and found no significant differences in PV accumulation at any time point (**Fig S1A**).

**Figure 1.**
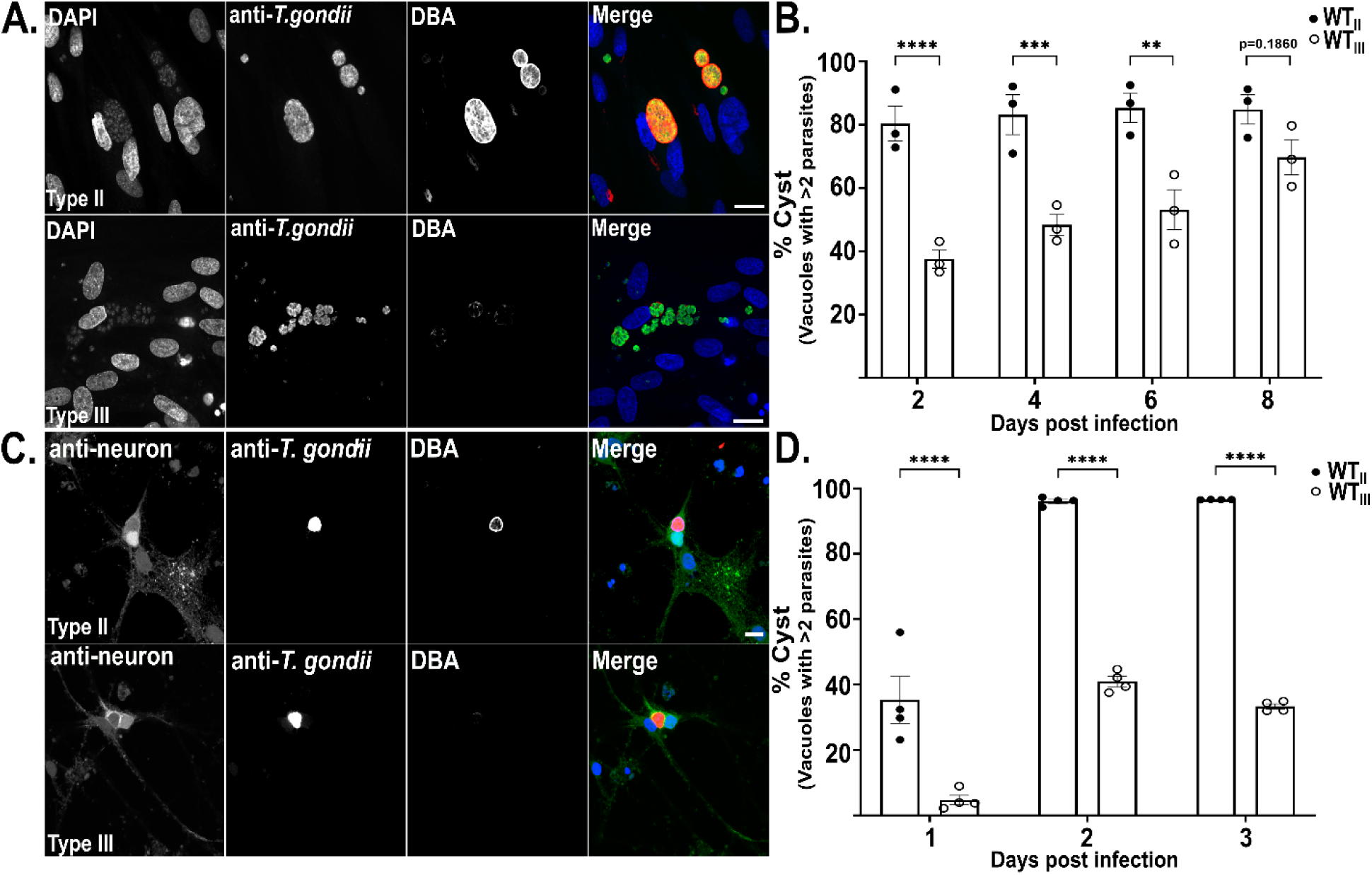
Type II parasites encyst more quickly than type III parasites *in vitro*. **A.** Representative images of WT_II_ and WT_III_ infected HFF cultures under alkaline stress and CO_2_ depletion at 6 days post infection (dpi). Fixed cultures were stained with DAPI (blue), anti-*T. gondii* antibodies (green), and dolichos biflorus agglutinin (DBA, red). Scale bar = 10µm. **B**. Quantification of DBA^+^ parasitophorous vacuoles (PVs) of WT_II_ and WT_III_ parasites overtime in HFFs. **C.** Representative images of WT_II_ and WT_III_ infected murine neurons at 3 dpi. Fixed cultures were stained with anti-neuron antibodies (green), anti-*T. gondii* antibodies (red), and DBA (cyan). Scale bar = 10µm. **D**. Quantification of DBA^+^ PVs of WT_II_ and WT_III_ parasites over time in murine neurons. **B**, **D** Bars, mean ± SEM, N = 6 wells/experiment, N= 3 – 4 experiments total. Each dot is the mean value of a single independent experiment. **B, D** **p≤0.005, ***≤0.0005, ****≤0.0001, two-way ANOVA, Sidak’s multiple comparison test compared to WT.

*T. gondii* does not persistently infect fibroblasts *in vivo* but does commonly encyst in neurons in the CNS (2–4, 30–32). In addition, *in vitro,* neurons spontaneously induce encystment (11, 13, 15, 12). To determine if these strain specific encystment differences also occurred in a more biologically relevant cell type, we infected murine primary neuron cultures (PNCs) with WT_II_ and WT_III_ parasites and tracked encystment rates over time. Consistent with the findings in alkaline stressed HFFs, from 1-3 dpi, we found that WT_II_ parasites encysted more quickly and at higher rates than WT_III_ parasites (**Fig 1 C-D**). Again, we found no significant differences in PV accumulation over time (**Fig S1B**). Collectively, these data indicate that WT_II_ parasites encyst more quickly and at higher levels than WT_III_ parasites in multiple *in vitro* models of encystment.

### Comparative transcriptomics of WT_II_ and WT_III_ infected neurons identifies encystment related genes

We next sought to use these strain-specific differences in encystment to identify high-priority encystment related genes by transcriptionally profiling murine PNCs infected with either WT_II_ or WT_III_ parasites for 24 hours (**Fig S2**). We chose this early time point to catch genes specifically involved in stage conversion rather than genes primarily associated with the bradyzoite or tachyzoite state (e.g., surface antigens). Our analysis identified 1041 genes that were differentially expressed (Log_2_(FC) ≥ 1 or Log_2_(FC) ≤-1; padj < 0.05). Of these 1041 differentially expressed genes (DEGs), 502 were upregulated and 539 were downregulated (**Fig. 2A and B and Supp Table 1**). *Rop18* was the gene with the highest differential expression between WT_II_ and WT_III_ parasites (**Fig 2A**, red dot), validating our analysis pipeline as *rop18* is highly expressed in type II strains but not in type III strains (33, 34). The identification of *rop18* also highlights that the DEGs defined by this study included encystment-related (**Fig 2A**, green dots) and encystment-independent (e.g., *rop18*) genes.

**Figure 2.**
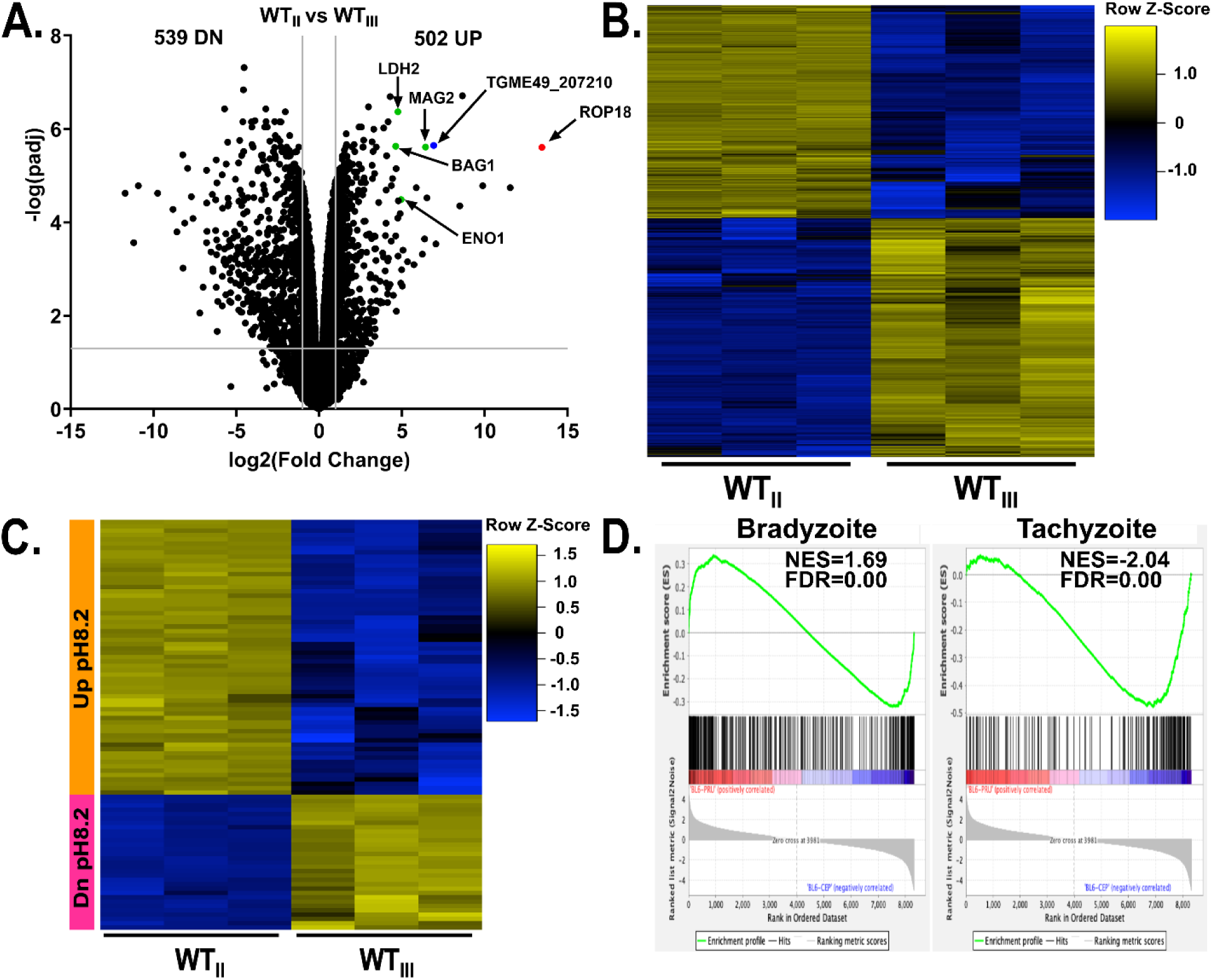
In murine neurons, type II parasites express more bradyzoite genes than type III parasites. Murine neurons were infected with WT_II_ or WT_III_ parasites for 1 day, followed by isolation and analysis of RNA**. A.** Volcano plot depicting differences in gene expression between WT_II_ and WT_III_ parasites in murine neurons. Genes with a log_10_ p value of -1.3 or greater (p value of ≤ 0.05, horizontal gray bar) and a log_2_ fold change -1 ≤ or ≥ 1 (vertical gray bars) were deemed “true” differentially expressed genes (DEGs). **B.** Heatmap of row z-score transformed 1041 DEGs (502 upregulated and 539 downregulated) between WT_II_ and WT_III_ parasites. **C.** Heatmap of row z-score transformed genes from the current dataset (WT_II_ vs WT_III_ parasites) that were also identified as differentially expressed in WT_II_ parasites grown in HFFs under traditional vs alkaline stress conditions (Boothroyd data set). **D.** GSEA enrichment plots showing bradyzoite gene set (genes upregulated at pH8.2) and tachyzoite gene set (genes downregulated at pH8.2) for WT_II_ and WT_III_ parasites grown in murine neurons. NES = Normalized Enrichment Score. FDR = False Discovery Rate.

To specifically identify encystment-related genes, we compared DEGs from this study to DEGs from WT_II_ (PRU) parasites grown in HFFs with or without alkaline stress (https://toxodb.org/toxo/app/record/dataset/DS_50943f57a2). We reasoned that in-common DEGs identified in different encystment models (different cell types, species of origin, pH) should be core encystment genes (i.e., independent of inducing stress). This comparison revealed that WT_II_ parasites in PNCs had a similar gene expression pattern as WT_II_ parasites converted to bradyzoites by alkaline stress, while WT_III_ parasites grown in PNCs had the opposite pattern (**Fig 2C**). We then used the alkaline stress data set to create gene sets associated with bradyzoites or tachyzoites. The transcriptome of WT_II_ parasites grown in PNCs had a positive enrichment score for the bradyzoite gene set (NES = 1.69) and negative enrichment score for the tachyzoite gene set (NES = - 2.04) (**Fig. 2D**).

Comparison of our 1041 DEGs with the alkaline stress DEGs yielded 173 DEGs in common (**Supp Table 1**). As we were interested in genes that helped the initiation or maintenance of the bradyzoite stage/encystment, we prioritized the subset of DEGs upregulated in both encysting parasites in neurons and HFFs (pH 8.1) (**Fig 3A**). To prioritize between these 63 genes, we reasoned that genes relevant to stage conversion or maintaining encystment only should be dispensable during the tachyzoite stage. Therefore, we analyzed the 63 genes by the fitness score identified in a genome wide CRISPR screen of parasites grown under tachyzoite conditions and/or available on ToxoDB (35). One gene (TGME49_267980) did not have a fitness score and so was removed from downstream analysis. As expected, most of these genes (47) had fitness scores ≥ 0 (**Fig. 3B**). We then ranked the 47 candidate genes by fold change. **Fig 3C** shows the top 10 genes ranked in this manner, several of which are genes known to be upregulated in bradyzoites (*mag2*, *enolase 1*, *LDH2*, *bag1*) (36–40). The most highly upregulated gene in this list was *TGME49_207210* which is predicted to code for a hypothetical protein.

**Figure 3.**
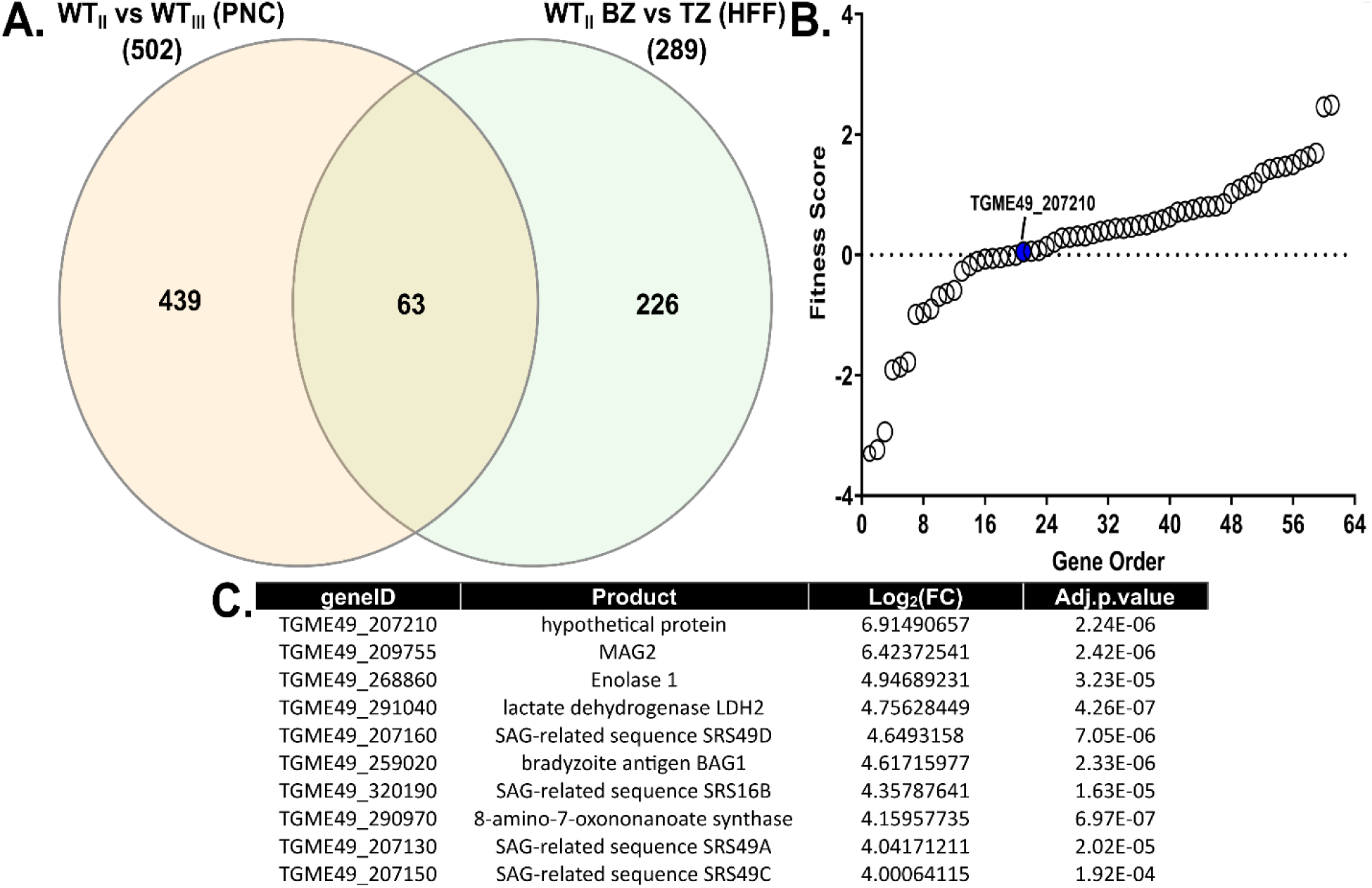
Bioinformatics analysis identifies *Tg207210* as highly upregulated during encystment. **A.** Venn Diagram showing overlap of upregulated differentially expressed genes in the murine neuron transcriptomics data set (this study) and alkaline stress transcriptomics data set. **B.** Plot of CRISPR fitness scores for 63 overlapping DEGs from **(A)**. **C.** Top 10 DEGs with fitness scores ≥ 0, ranked by fold change.

### *TGME49_207210* is a small protein that is highly expressed in bradyzoites and is dispensable for tachyzoites

Many other studies consistently identified *TGME49_207210* as upregulated in bradyzoites (5, 41, 22, 17, 26) and its orthologs are only found in Apicomplexa that form tissue cysts (**Fig 4A**). The conserved nature of this gene in tissue cyst forming Apicomplexa suggested that *TGME49_207210* plays an important role in stage conversion and/or tissue cyst formation. Given that the predicted protein is only 110 aa, we decided to name *TGME49_207210* <u>s</u>mall <u>c</u>yst <u>e</u>nhancing <u>p</u>rotein or *scep/*SCEP.

**Figure 4.**
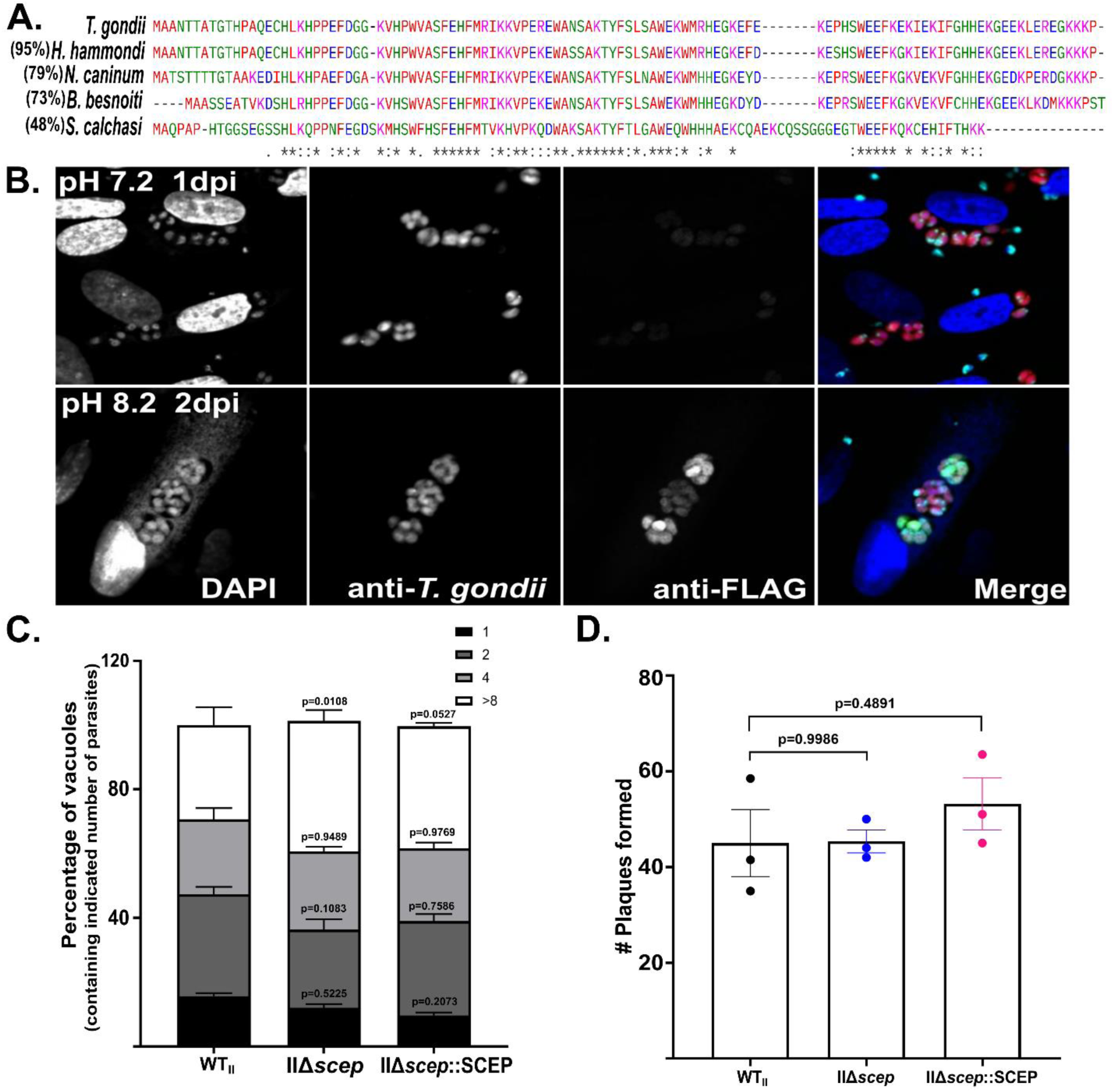
***Scep*’s homologs are only found in tissue cyst forming Apicomplexa and *scep* does not influence the lytic cycle**. **A.** Multiple sequence alignment of *Tg207210/*SCEP protein from tissue cyst forming Apicomplexa parasites. Percentages denote UniProt sequence identity between *T. gondii* SCEP and others. Red = hydrophobic amino acids (aa), Blue = acidic/negative charged aa, magenta= basic/positively charged aa, green = other aa (e.g., polar). **B**. Representative images of FLAG tagged SCEP expression in tachyzoites or bradyzoites. HFFs were infected with IIΔ*scep*::SCEP parasites and grown under tachyzoite conditions (pH 7.2) for 1 dpi or bradyzoites conditions (pH 8.2) for 2 dpi. Fixed cultures were stained with anti-*T. gondii* antibody (red, parasites), anti-FLAG antibody (green, SCEP), DBA (Cyan), and DAPI (blue). Scale bar = 20µmScale bar = 20µm. **C.** Replication assay of identified strains at 1 dpi. Percentages of PVs containing the indicated number of parasites. Bars, mean ± SEM. N = 100 PVs/coverslip, 2 coverslips/experiment, 3 independent experiments. Two-way ANOVA, Dunnett’s multiple comparison test compared to WT_II_. **D**. Quantification of plaques for identified strains. HFFs were infected with 250 parasites of the identified strains. At 10 dpi, cultures were fixed, stained, and the number of plaques quantified using light microscopy. Each dot = 1 experiment, n = 3 independent experiments. Bars, mean ± SEM. ns = not significant, one-way ANOVA, Dunnett’s multiple comparison test compared to WT_II_.

A previous study predicted that *scep*’s 5’ UTR has a binding site for BFD1, the transcription factor that drives the bradyzoite program (18). Using quantitative PCR (qPCR), we confirmed that *scep* shows negligible expression in neurons infected with type II strains that lack *bfd1* or its partner *bfd2/rocy1* (**Fig S3**) (18, 16, 17). We then used CRISPR/Cas9 to engineer a type II strain that lacks *scep* (IIΔ*scep*) as well as a complemented strain (IIΔ*scep*::SCEP) that ectopically expresses a C-terminally FLAG-tagged *scep* under the endogenous promoter. We validated the deletion and reintegration of *scep* in our transgenic strains using a locus specific PCR that amplifies the 333-bp coding sequence of *scep* (**Fig S4**). Using qPCR to analyze RNA harvested from murine PNCs infected with parental and transgenic parasite lines, we confirmed the expression of *scep* in the complemented strain (**Fig S5,** ∼2.4 fold over WT). We validated the protein expression of *scep* in the complemented strain by staining for the FLAG tag in infected HFFs. Consistent with *scep* being exclusively expressed in bradyzoites, FLAG staining was only observed when infected cultures were switched to bradyzoite-inducing conditions (**Fig 4B, C**).

To assess the effect of *scep* on tachyzoite growth, we performed both a replication assay and a plaque assay. For the replication assay, we infected confluent monolayers of HFFs with WT_II_, IIΔ*scep*, or IIΔ*scep*::SCEP parasites and then enumerated the number of parasites per PV at 24 hours post infection (hpi). We found that IIΔ*scep* and IIΔ*scep*::SCEP had WT_II_ levels of replication (**Fig 4D**). For the plaque assay, we infected confluent HFF monolayers with WT_II_, IIΔ*scep*, or IIΔ*scep*::SCEP parasites and quantified the number of plaques at 10 dpi (**Fig 4E**). We found that IIΔ*scep* and IIΔ*scep*::SCEP parasites formed similar numbers of plaques compared to WT_II_ parasites. Collectively, these data confirm that *scep* is a bradyzoite specific gene that is dispensable during the tachyzoite stage.

### *scep* is required for full *in vitro* cyst formation

To assess how *scep* affects encystment, we infected murine PNCs with WT_II_, IIΔ*scep* and IIΔ*scep*::SCEP parasites and tracked cyst formation using DBA staining. We observed a decrease in DBA^+^ PVs in cultures infected with IIΔ*scep* parasites compared to cultures infected with WT_II_ or IIΔ*scep*::SCEP parasites (**Fig 5A**). To quantify this defect, we analyzed cultures at 3 dpi with the previously described automated pipeline (12). Compared to WT_II_ and IIΔ*scep*::SCEP parasites, IIΔ*scep* parasites showed a ∼ 50% reduction in encystment (**Fig 5B**). To ensure that this decrease in encystment was not due to a decrease in overall parasite survival of IIΔ*scep* parasites, we tracked the accumulation of total number of PVs over time, finding no significant differences in the accumulation of PVs between any of the strains (**Fig S6**). Having shown that IIΔ*scep* parasites had reduced encystment in murine neurons, we sought to test the role of *scep* in encystment in human neurons by differentiating H9 embryonic stem cells (hES) into cortical neurons (hPSC neurons), which we infected with the relevant strains. At 3 dpi, we assessed encystment rates. Again, we found an ∼ 50% encystment defect for the IIΔ*scep* parasites compared to WT_II_ parasites. The IIΔ*scep*::SCEP parasites showed a partial recovery of the encystment phenotype (**Fig 5C**). Collectively, these results suggest that *scep* plays an important role in enabling parasite encystment in murine and human neurons *in vitro*.

**Figure 5.**
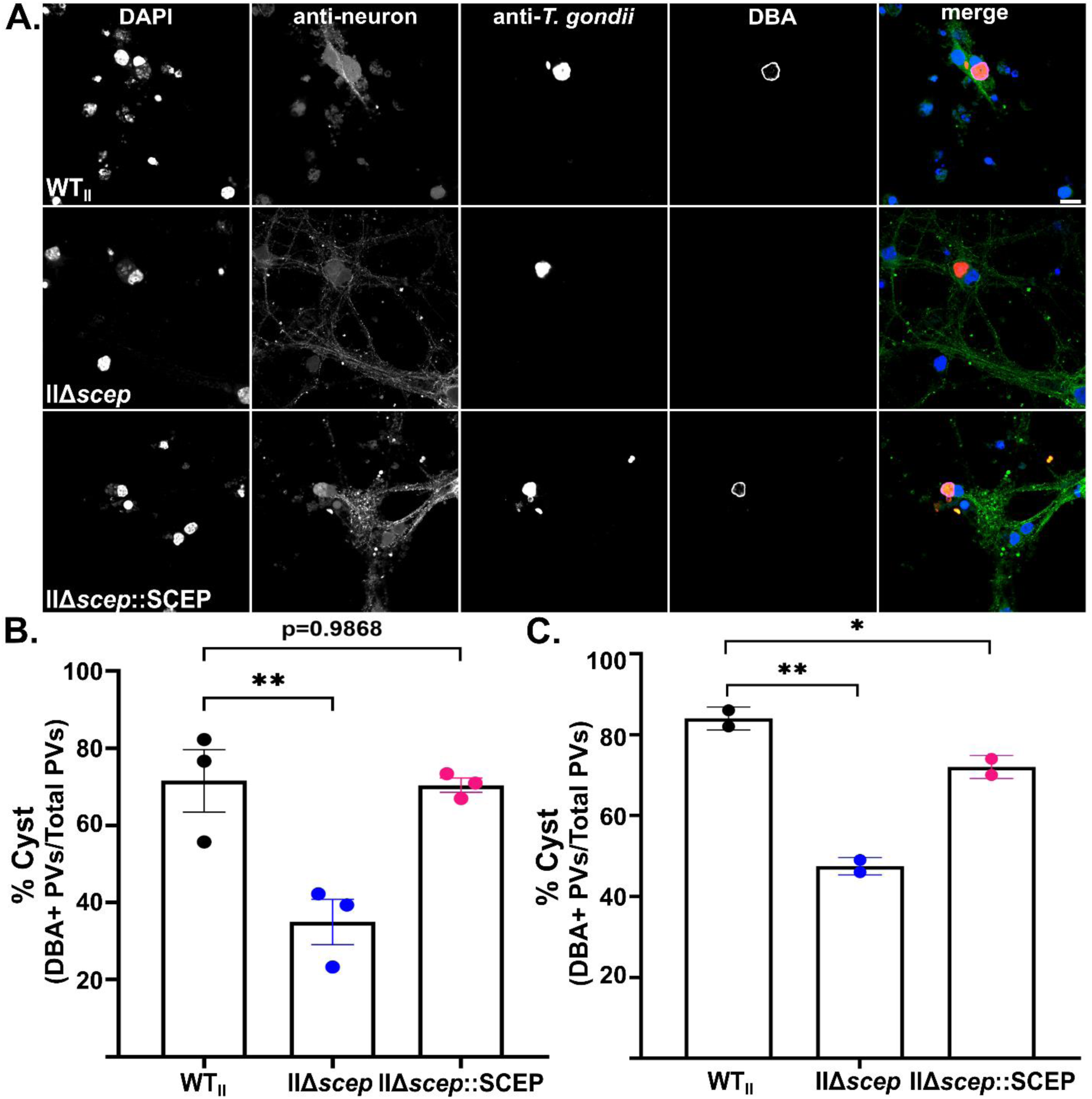
*Scep* enhances encystment in murine and human neurons. **A.** Representative images of murine neurons infected with listed strains. Murine neurons were infected with the identified strains (MOI-0.1) for 3 dpi. Fixed cultures were stained with anti-neuron antibodies (green), anti-*T. gondii* antibodies (red, parasites), DBA (Cyan), and DAPI (blue). Scale bar = 20µm. **B.** Quantification of the percentage of DBA^+^ PVs of identified strains at 3 dpi in murine neurons. Bars, mean ± SEM, N = 6 wells/experiment, 3 experiments total. **p≤0.005, one-way ANOVA, Dunnett’s multiple comparison test compared to WT_II_. **C.** As in (**B**) except in human neurons. Bars, mean ± SEM, N = 200 neurons/experiment, 2 experiments total. *p≤0.05, **p≤0.005, one-way ANOVA, Dunnett’s multiple comparison test compared to WT_II_.

### *scep* enhances persistent encystment *in vivo*

We next sought to test the role of *scep in vivo* by infecting C57Bl/6 mice with either WT_II_, IIΔ*scep*, or IIΔ*scep*::SCEP parasites and harvesting brains at 3 and 8 wpi. Overall CNS parasite burden was determined by performing qPCR for the *T. gondii*-specific gene B1 on DNA isolated from brain homogenates. CNS cysts were quantified using immunofluorescent assays on tissue sections stained with a polyclonal anti-*T. gondii* antibody and DBA. Consistent with *scep* being dispensable for tachyzoites, all groups showed similar weight loss during the first 10 days of infection (**Fig S7A, B**), and, at 3 wpi, comparable overall CNS parasite burdens (**Fig 6A**) and macrophage/ microglial and T cell numbers (**Fig S8A, B**). Conversely, mice infected with IIΔ*scep* parasites showed a significant decrease in CNS cyst counts versus mice infected with WT_II_ parasites (**Fig 6B**). In addition, when we quantified individual cyst size, we found that IIΔ*scep* parasites produced significantly smaller cysts compared to WT_II_ parasites (**Fig 6C**). By 8 wpi, compared to mice infected with WT_II_ parasites, IIΔ*scep* infected mice showed significant decreases in overall parasite burden, cyst counts, cyst size (**Fig 6D-F**) and CNS macrophage/microglial and T cell numbers (**Fig S8C, D**).

**Figure 6.**
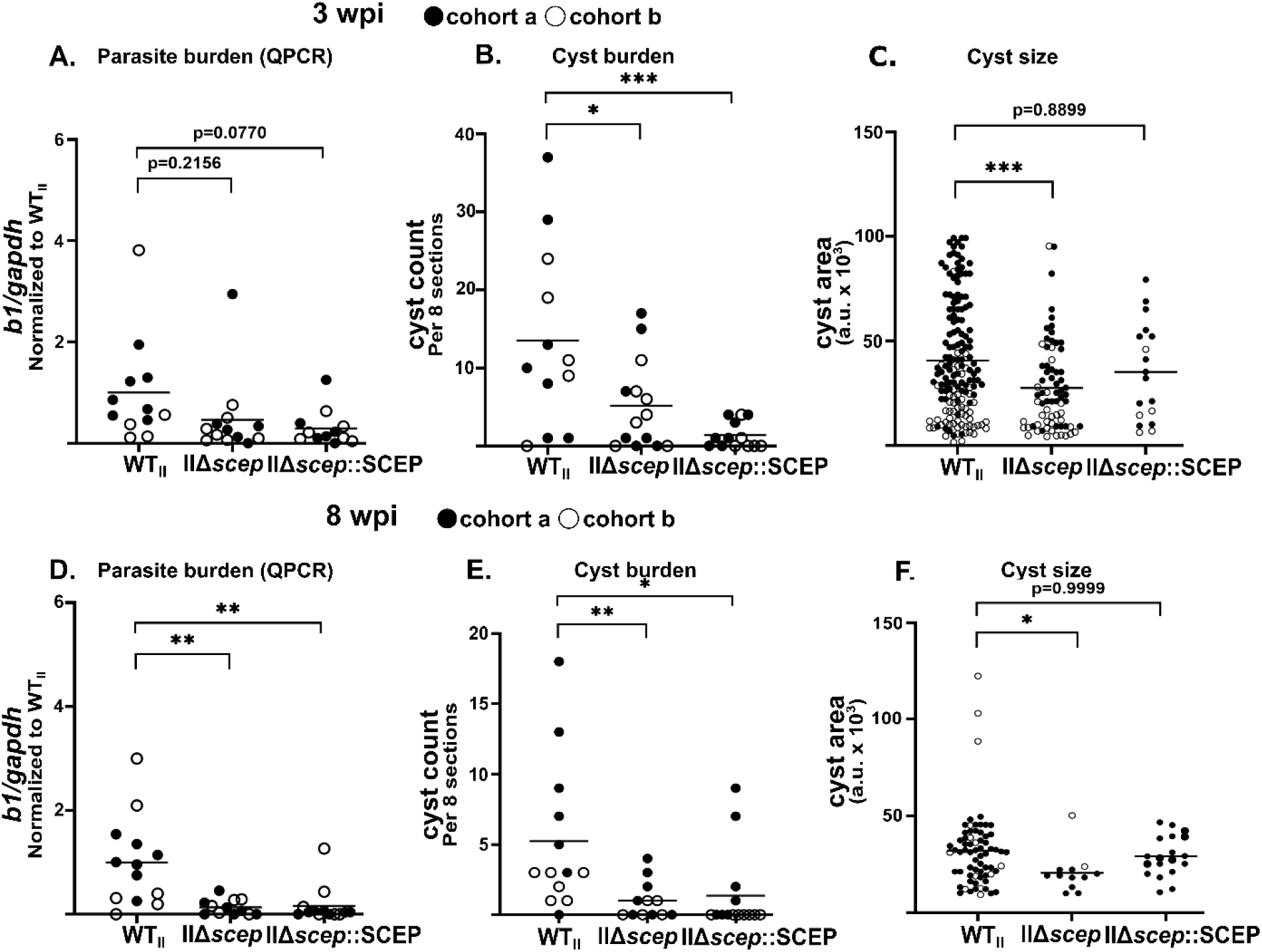
*Scep* influences cyst burden and size *in vivo*. Mice were infected with listed strains. Brains were harvested and analyzed at 3 and 8 wpi. **A.** Quantification of *T. gondii* gene B1 by qPCR at 3 wpi. **B.** Quantification of cyst burden (*T. gondii*^+^DBA^+^) at 3 wpi. Graph shows total number of cysts per 8 sections per mouse. **C.** Quantification of the size of each cyst from **B**. **D-F.** As in **A-C**, except at 8 wpi. **A-F.** N = two independent mouse cohorts (open and filled circles), N = 4-7 mice per *T. gondii* strain per cohort, Bars, mean of all mice. **A, B, D, E**- *p≤0.05, **p≤0.005, ***≤0.0005, two-way ANOVA, Sidak’s multiple comparison test compared to WT_II_. **C, F.** *p≤0.05, Kruskal-Wallis test, Dunn’s multiple comparison test compared to WT_II_.

While our complemented strain had complemented the KO phenotype *in vitro*, IIΔ*scep*::SCEP parasites failed to do so *in vivo* (**Fig 6B,E**). To be rigorous, we generated a second, independent *scep* knockout strain (IIΔ*scep’*). The IIΔ*scep’* strain had no defect in the tachyzoite stage (**Fig S9**) and showed an ∼50% reduction in encystment in the murine neurons at 3 dpi (**Fig S10**). Having confirmed the same *in vitro* defect, we infected mice with WT_II_ or IIΔ*scep’* parasites, harvested brain at 3 and 8 wpi, and performed the same analyses as in **Fig 6**. We again found that all mice showed similar weight loss during the first 10 days of infection (**Fig S11A**). At 3 wpi, as expected, we found no difference in overall parasite burden (B1) (**Fig S11B**). Unexpectedly, we found no difference in cyst counts (**Fig S11C**) as several IIΔ*scep’* infected mice had many small cysts. Akin to the IIΔ*scep* strain, the IIΔ*scep’* strain consistently produced smaller cysts than the WT_II_ strain (**Fig S11D**). By 8 wpi, we found a trend for a decrease in overall parasite burden (B1) and a significant decrease in CNS cyst counts and cyst size for IIΔ*scep’* parasites (**Fig S11E-G**). Collectively, using two independent *scep* knockouts, these data suggest that *scep* plays an important role in the establishment and persistence of *T. gondii* cysts *in vivo*.

## Discussion

In this study, we sought to build upon our prior work that suggested a type II and type III strain might have differences in encystment propensity. Using *in vitro* models of encystment, we determined that the type II (Pru) and type III (CEP) parasites have intrinsic differences in their propensities to encyst. We then leveraged these differences to identify *T. gondii* genes relevant to the bradyzoite stage, which led us to *TGME49_207210* or *scep*. By knocking out *scep*, we showed that *scep* plays a role in encystment *in vitro* and *in vivo*.

While our original work suggested that these type II and type III strains had differences in encystment propensity, as those data came from *in vivo* work (26), it was impossible to segregate if those differences arose from any number of factors present during *in vivo* infection (e.g., immune response, dissemination speed). The use of *in vitro* systems eliminated these external factors and revealed that the type II strain intrinsically encysts more efficiently than the type III strain, which we confirmed transcriptionally (**Fig 2A**). We do not know if this difference arises from baseline differences in BFD1 expression as has been shown for other strains (42) or a different mechanism. Regardless, this intrinsic difference suggests the F1 progeny of the IIxIII cross (43) could be used to identify genetic factors that influence encystment propensity, akin to how strain crosses were used to identify genes relevant to acute virulence (34, 44–48).

That *scep* is required for full encystment *in vitro* in 2 different models of encystment (alkaline stress, neurons) and 2 different species (mouse, humans) highlights the importance of *scep* in conversion to bradyzoites and/or encystment. We do not know how *scep*-deficient cysts differ from WT cysts, but the *in vivo* data (**Fig 6, Fig S11**) suggests they are less fit. This phenotype is different than other bradyzoite specific genes such as MAG2 and CST1. Loss of MAG2 had no impact on cyst formation *in vitro* or *in vivo* (39). Loss of CST1, the major DBA binding cyst wall protein, does not affect cyst formation *in vitro* but leads to fewer and more fragile cysts *in vivo* at 4 wpi (29). These differences suggest that *scep* plays a distinct role in bradyzoite conversion/encystment.

The *scep*-deficient phenotype is also different than a loss of BFD1. When BFD1 is lacking, no bradyzoites or cysts are produced *in vitro* or *in vivo*, and this inability to convert to bradyzoites leads to increased CNS pathology and long-term mortality (18, 6). Here we show that a lack of *scep* leads to decreased persistence *in vivo* without increasing CNS pathology or mortality. This difference offers the opportunity to define how the immune response changes in the setting of “unstable” cysts. Additionally, this decrease in persistence without immune pathology, *scep*’s conservation among tissue cyst forming Apicomplexa, and a lack of homology to any known mammalian protein suggest that *scep* and its paralogs may be good therapeutic targets for the development of curative drugs for this class parasites.

In summary, here we have shown that SCEP, a protein of unknown function, plays an important role in encystment *in vitro* and *in vivo*. Future studies will need to define SCEP’s molecular mechanism, how SCEP influences bradyzoite transcription and/or cyst structure, and how the host immune response changes when SCEP is lacking. A molecular understanding of how SCEP functions will be required to effectively target SCEP to improve long-term outcomes in tissue cyst forming Apicomplexa.

## Methods

### Ethics statement

All procedures and experiments were carried out in accordance with the Public Health Service Policy on Human Care and Use of Laboratory Animals and approved by the University of Ari-zona’s Institutional Animal Care and Use Committee (#12–391). All mice were bred and housed in specific-pathogen-free University of Arizona Animal Care facilities.

### Parasite maintenance

The parasite strains used in this study were maintained through serial passage in human foreskin fibroblasts (HFFs) using Dulbecco modified Eagle medium (DMEM) supplemented with 10% fetal bovine serum, 2mM glutagro and 100IU/ml penicillin and 100μg/ml streptomycin (cDMEM). Parasites not designated for bradyzoite differentiation were incubated in 37°C with 5% CO_2_ incubator.

### Parasite strains

*PruΔhpt* (*IIΔhpt*) and *CEPΔhpt* (*IIIΔhpt*) strains in which the endogenous gene for hypoxanthine xanthine guanine phosphoribosyl transferase (HXGPRT) (gift of Dr. John Boothroyd) has been deleted were used as wildtype strains in this study. The *Tg207210* targeting CRISPR-Cas9 plasmids (*Tg207210 5’ sgRNA* and *Tg207210 3’ sgRNA*) were constructed from sgUPRT using a previously described Q5 mutagenesis protocol (New England Biolabs, Ipswich, MA). Plasmids and primers used to make and validate new strains are listed in **Supplemental Table 2**.

To disrupt *Tg207210* locus in IIΔ*hpt* parasites, the parasites were co-transfected with three plasmids: two CRISPR/CAS9 plasmids targeting 500 bp upstream (*Tg207210* 5’ sgRNA) and downstream (*Tg207210* 3’ sgRNA) of the *Tg207210* coding sequence along with pTKO plasmid containing homology region surrounding the selectable marker hypoxanthine phosphoribosyltransferase (HXGPRT) cassette. Parasites were then selected for expression of HXGPRT using media containing 25 mg/ml mycophenolic acid (MPA) and 50 mg/ml xanthine, prior to cloning by limiting dilution. The positive clones were subsequently screened by PCR to confirm disruption of the *Tg207210* locus. Complemented parasites were generated by transfecting IIΔ*207210* parasites with 50μg of linearized plasmid DNA harboring FLAG-tagged *Tg207210* construct and a bleomycin resistance marker. Selection for bleomycin resistance was performed as previously described. Post-transfection freshly egressed parasites were resuspended in DMEM supplemented with 50μg/ml of Zeocin (InvivoGen, 11006-33-0) for 4 h and then added to HFF monolayers supplemented with 5μg/ml Zeocin to select for integrants. This process was repeated 3 times prior to plating by limiting dilution to isolate single clones. Single clones were subsequently screened by PCR for *Tg207210* integration.

### *T. gondii* transfection

Infected HFFs were scraped and syringe-lysed using 25-gauge and 27-gauge needles to release the parasites. These syringe-released parasites were passed through 5-μm pore filter to remove host-cell debris and pelleted by centrifugation (1,500 rpm for 7 min). Parasites were then resuspended in 400μl of cytomix electroporation buffer (10 mM KPO4, 120 mM KCl, 150μM CaCl2, 5 mM MgCl2, 25 mM HEPES and 2 mM EDTA) supplemented with 2 mM ATP and 5 mM GSH. Electroporation was performed in 4 mm cuvettes using an ECM 830 Square Wave electroporator (BTX) with the following settings: two pulses, 1.7 kV, 176μs pulse length and 100ms interval.

### Mice

Mice used in this study were originally purchased from Jackson Laboratories (# 007906, C57BL/6 background) and then bred in the University of Arizona Animal Center. Mice were inoculated with 10,000 freshly syringe-lysed parasites diluted in 200μl of USP grade phosphate buffered saline (PBS). Age- and sex-matched mice were used.

### Primary murine neuron culturing

Mouse primary cortical neurons were harvested from E17 mouse embryos obtained from pregnant mice. Dissections of E17 cortical neurons were performed as described previously (49). Primary neuronal cell cultures were generated by methods described previously with minor modifications. Culture plates were prepared by coating with 0.001% poly-L-lysine solution (Millipore Sigma, P4707, diluted in water 1:10) for plastic surfaces and 100μg/ml poly-L-lysine hydrobromide (Sigma, P6282, dissolved in borate buffer, pH 8.4) for glass surfaces overnight. They were washed three times for 10 minutes each with water and transferred to plating media (MEM, 0.6% D-glucose, 10% FBS). Neurons were seeded at appropriate densities: 120,000 in 24 well plates with coverslips for confocal imaging and 40,000 in 96 well plates for use on the Operetta platform. Four hours after plating, full media exchange to neurobasal media (Neurobasal base media, 2% B27 supplement, 1% L-glutamine and 1% penicillin-streptomycin) was performed. On day in vitro (DIV) 4, neurons received a half volume media change of neurobasal media with 5μM cyto-sine arabinoside (AraC, Millipore Sigma, C6645) to stop glial proliferation. One third media exchanges with neurobasal media occurred every 3–4 days thereafter. All experiments were performed on 10 DIV neurons.

### RNA sequencing and transcriptomic analysis

RNA sequencing on *T. gondii* infected in primary murine neurons was performed as previously described (50). Primary murine neuronal cell cultures were infected with either PRU (Type II) or CEP (Type III) parasites at an MOI 5 for 24 hours prior to total RNA isolation. Total RNA was extracted using the Direct-zol RNA Miniprep Kit and protocol (Zymo Research, R2051). Samples were sent to Novogene for quality control, library preparation, and sequencing. Paired-end sequencing was performed on an Illumina NovaSeq 6000 at 20 million reads per sample. Initial QC and adapter trimming were performed by Novogene.

Transcript-level counts were summarized to genes using the TxImport package (51) and *T. gondii* ME49 gene annotation from ToxoDB (https://toxodb.org/toxo/app/record/dataset/DS_3b9b32f914). Data were filtered and normalized with the EdgeR package (52) by the trimmed mean of *M*-values method. Genes with less than one count per million in 3 of the samples were filtered out. The VOOM function in Limma (53) was used to variance stabilize the filtered, normalized data. Differential gene expression analysis was performed with Benjamini-Hochberg correction with Limma. Gene set enrichment analysis (GSEA) was done using GSEA software (Broad Institute, version 4.0.2) (54). Gene sets for tachyzoite and bradyzoite signatures used in Figure 2D were generated from an available data set on ToxoDB (https://toxodb.org/toxo/app/record/dataset/DS_994d646c6a) comparing parasites cultured under alkaline stress over time. CRISPR Fitness scores for Figure 3B were generated from an available data set on ToxoDB (https://toxodb.org/toxo/app/record/dataset/DS_67a1fa96b1) (35)

### Plaque assay

Confluent monolayers of HFFs were infected with 250 tachyzoites of the indicated strains in cDMEM and cultures were left undisturbed for 10 days to allow for development of plaques after which the media in the cultures was aspirated and the cultures were fixed in ice-cold 100% methanol for 10min. Fixed monolayers were stained with crystal violet for 15 mins at room temperature. Stained monolayers were then analyzed by light microscopy for the number of plaques in the HFF monolayers.

### *T. gondii* intracellular growth assays

For the growth assay, parasite growth rate was determined using previously described methods which employ a direct parasite-per-vacuole scoring approach (55). Briefly, freshly syringe lysed parasites (MOI 1) were added to confluent HFF monolayers grown on glass coverslips and spun down at 300 rpm for 1 min. After 1h, the cultures were then washed to remove noninvaded parasites. At 24 hpi, infected monolayers were fixed, permeabilized.

### Cyst assays

Confluent HFF monolayers and primary neurons were cultured on glass coverslips, 96 well plates (Perkin Elmer; 6055302), or 6 well plates as indicated and infected with parasites at the MOIs indicated in the figure legends. For the alkaline stress model, HFFs were infected with parasites for 4 hours under non-cyst inducing conditions (pH 7.1 and CO_2_ = 5%) to allow the parasites to invade. After 4 hours, the media was changed to cyst inducing conditions (50 mM HEPES [pH 8.1] in RPMI supplemented with 1% fetal bovine serum, penicillin, and streptomycin). Media changes occurred every 2 days to maintain pH levels. For primary neuronal cell cultures, parasites were simply added to culture at the indicated MOIs. For Operetta analyses, entire wells were imaged at 20x (69 total fields of view). 5–10 wells were imaged per experiment depending on the assay. Cells were fixed at the indicated timepoints and stained as described below. Images were then analyzed with Harmony software as previously described.

### Immunofluorescence microscopy

For immunofluorescence assays, cells were fixed with 4% paraformaldehyde for 15 min. The cells were then permeabilized and blocked for 60 min with 0.1% (vol/vol) Triton-X 100 in PBS (pH 7.4), typically with 3% (wt/vol) goat serum. For Operetta analyses and confocal microscopy of parasites in the alkaline stress induced model of encystment, cells were incubated overnight with Biotinylated-DBA at 1:500 and rabbit anti-*T*. *gondii* polyclonal antibody (Invitrogen PA17252) at 1:10,000, followed by incubation with Strepavadin-647and anti-rabbit Alexa Fluor-488 for 1 hour. For Operetta analyses and confocal microscopy of parasites in murine PNCs, cells were stained with anti-neuron (mouse anti-TUJ1, Millipore Sigma, MAB1637) at 1:500, rabbit anti-*T*. *gondii* polyclonal antibody (Invitrogen PA17252) at 1:10,000 and biotinylated-DBA at 1:500, followed by incubation with Strepavadin-647, anti-mouse Alexa Fluor-488, and anti-rabbit Alexa Fluor-568 secondary antibodies at 1:500 (Molecular Probes) for 1 hour. For 96 well plates (Operetta analyses), wells were covered with 100 μl of Fluoromount-G (SouthernBiotech 0100–01) diluted 1:50 in 1x PBS. Coverslips were mounted on slides using Prolong Diamond (Thermofisher).

### Tissue preparation for histology and DNA extraction

At appropriate times post infection, mice were anesthetized with CO_2_ asphyxiation and transcardially perfused with ice cold PBS. The left half of the mouse brain was fixed in 4% paraformaldehyde in phosphate buffer and kept at 4°C overnight, rinsed in PBS, and then was embedded in 30% sucrose. Post fixation, brains were sectioned into 40μm thick sagittal sections using a freezing sliding microtome (Microm HM 430).

Sections were stored in the cryoprotective media (0.05 M sodium phosphate buffer containing 30% glycerol and 30% ethylene glycol) as free-floating sections until stained and mounted onto slides. The frontal part of right half of the brain were flash frozen and stored at -80 °C until used for DNA extraction.

### Quantitative real time PCR

For quantification of parasite burden, genomic DNA from the right frontal lobe of the frozen brain was isolated using DNeasy Blood and Tissue kit (69504, Qiagen), following the manufacture’s protocol. The *T*. *gondii*-specific, highly conserved 35-fold repeat B1 gene was amplified using SYBR Green fluorescence detection with the Eppendorf Mastercycler ep realplex 2.2 system. GAPDH was used as control to normalize DNA levels. Results were calculated as previously described.

### Enumeration of brain cyst burden

For enumeration of cysts, sagittal brain sections were washed and blocked in 3% Goat Serum in 0.3% TritonX-100/TBS for 1 hour. Sections were then incubated with biotinylated-DBA (Vector Laboratories 1031, 1:500) and rabbit anti-*T*. *gondii* polyclonal antibody (Invitrogen PA17252) at 1:10,000 for 24 hours at room temperature, followed by incubation with 647 Streptavidin (Invitrogen, 1:500) and anti-rabbit Alexa Fluor 568 for 1 hour. Sections were mounted on glass slides using Fluoromount-G. The number of cysts were enumerated using a standard epifluorescent microscope (EVOS microscope). Only objects that stained for DBA and Alexa Fluor 568 were quantified as cysts. For cyst counts, 8 sections per mouse were analyzed for all groups. For all analyses, investigators were blinded to the genotype of the mouse until after the data were collected.

### Immune cell quantification

To stain for microglial cells/macrophages and T cells, sagittal brain sections were washed, pretreated with 0.6% H_2_O_2_ in 0.3%Triton-X/TBS for 40 minutes, and blocked with 3% Goat Serum in 0.3% Triton-X/TBS for 1 hour. Sections were stained with one of the following antibodies: polyclonal rabbit anti-Iba1 (019-19741, Wako Pure Chemical Industries, Ltd., 1:3000) or monoclonal hamster anti-mouse CD3ε 500A2 (550277, BD Pharmingen, 1:300) in 1% Goat Serum/0.3%Triton-X/TBS overnight. Subsequently, sections were stained with the appropriate secondary antibodies: biotinylated goat anti-rabbit (BA-1000, Vector Laboratories, 1:500) or biotinylated goat anti-hamster (BA-9100, Vector Laboratories, 1:500) in 1% Goat Serum/0.3%Triton-X/TBS for 1 hour. For detection of biotinylated antibodies, sections were treated with ABC (32020, Thermo Fisher) for 1 hour which was followed by 3,3′-Diaminobenzidine (DAB) (SK-4100, Vector Laboratories). Brain sections were then washed with 0.1M Tris HCl, mounted with 0.1M Tris pH 7.4, followed by dehydration in an ethanol series (50%, 50%, 75%, 95%, 100%, Xylenes). Slides were then cover slipped with Depex mounting media.

To quantify Iba1^+^ and CD3^+^ cells, light microscopy was used to image eight fields of view (FOV) in the cortex of three brain sections per mouse. FIJI software (56) was utilized to manually quantify the number of Iba1^+^ cells/FOV and CD3^+^ cells/FOV in a blinded manner. Numbers of Iba1^+^ cells or CD3^+^ cells were averaged for each mouse to calculate an average of Iba1^+^ or CD3^+^ immune cells per brain section per mouse (57)

### Generation of hPSC neurons

H9 human embryonic neural stem cells (NSCs) derived from the NIH approved H9 embryonic pluripotent stem cells (WiCell WA09) were purchased from the University of Arizona iPSC core (https://stemcells.arizona.edu/) and expanded on NSC expansion medium (NEM) (Thermofisher, Cat # A1647801) as previously described (49).

## Acknowledgements

We thank Michael Reese (Associate Professor, UTSW), and the Koshy lab for helpful discussions and contributions, especially Kaitlin Thomas for careful reading and editing of this manuscript. This project was supported by the NIH (National Institute of Allergy and Infectious Diseases (F31AI147711 [J.A.K.], AI147756 [A.A.K.], AI157247 [A.A.K., C.A.H.], https://www.niaid.nih.gov/; National Cander Institute (P30 CA023074) (UACC microscopy core), https://www.cancer.gov/) and the University of Arizona (A.A.K.). The funders had no role in study design, data collection and analysis, decision to publish, or preparation of the manuscript.

## SUPPLEMENTAL FIGURES

**Figure S1.**
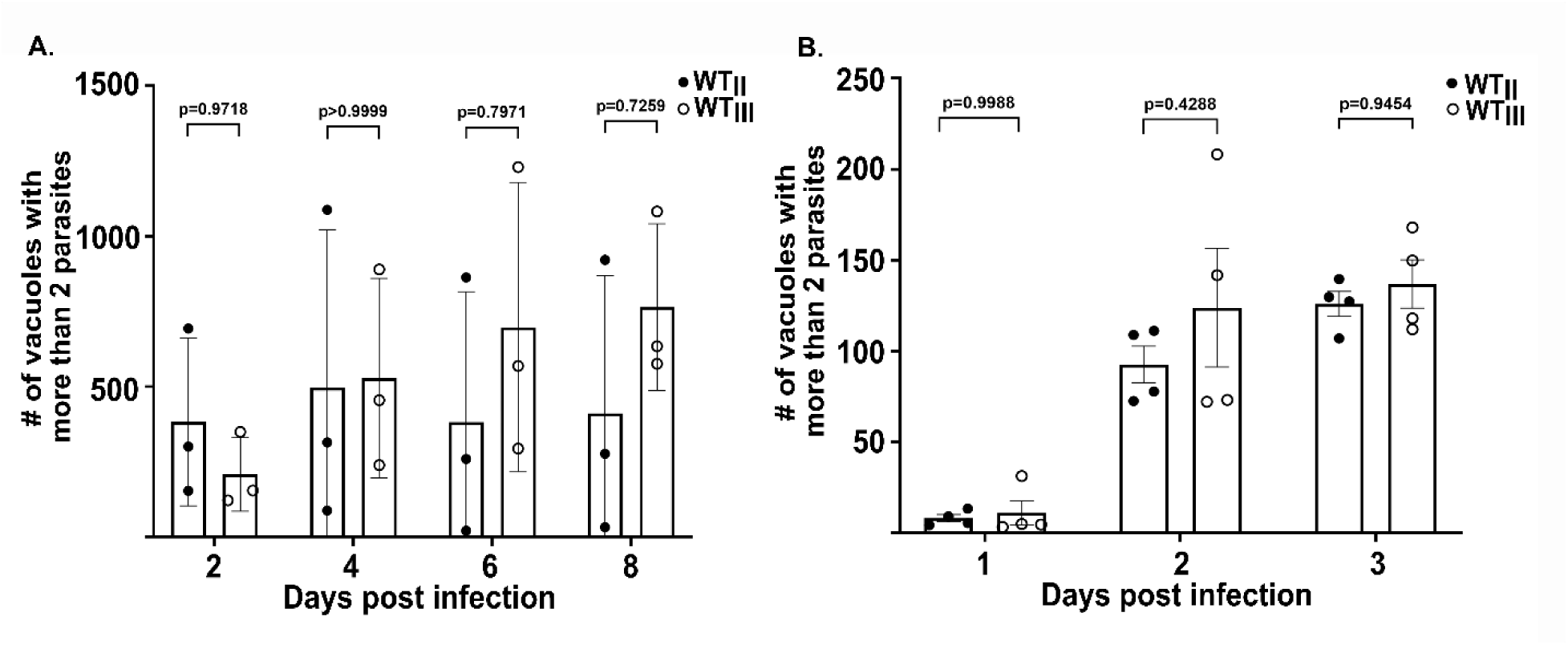
Type II and type III parasites have similar total parasitophorous vacuole numbers in HFFs and neurons. **A.** Quantification over time of the total number of parasitophorous vacuoles with 2 or more parasites in alkaline stressed HFFs. **B.** As in **A** but in murine neurons. Bars, mean ± SEM, Black dots = 1 experiment, N = 6 wells/experiment, 3-4 experiments total. Two-way ANOVA, Sidak’s multiple comparison test compared to WT_II_.

**Figure S2.**
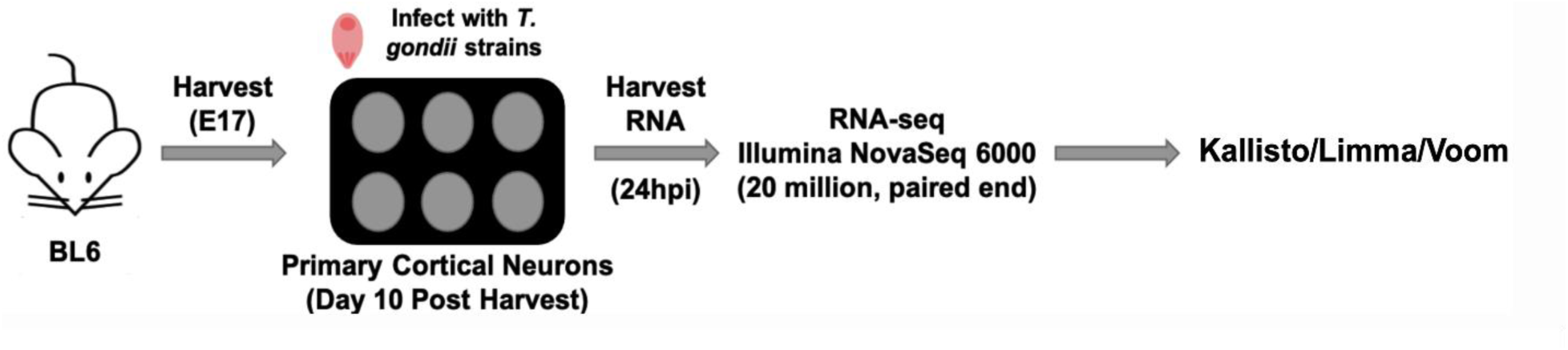
Schematic representation of RNA-seq workflow

**Figure S3.**
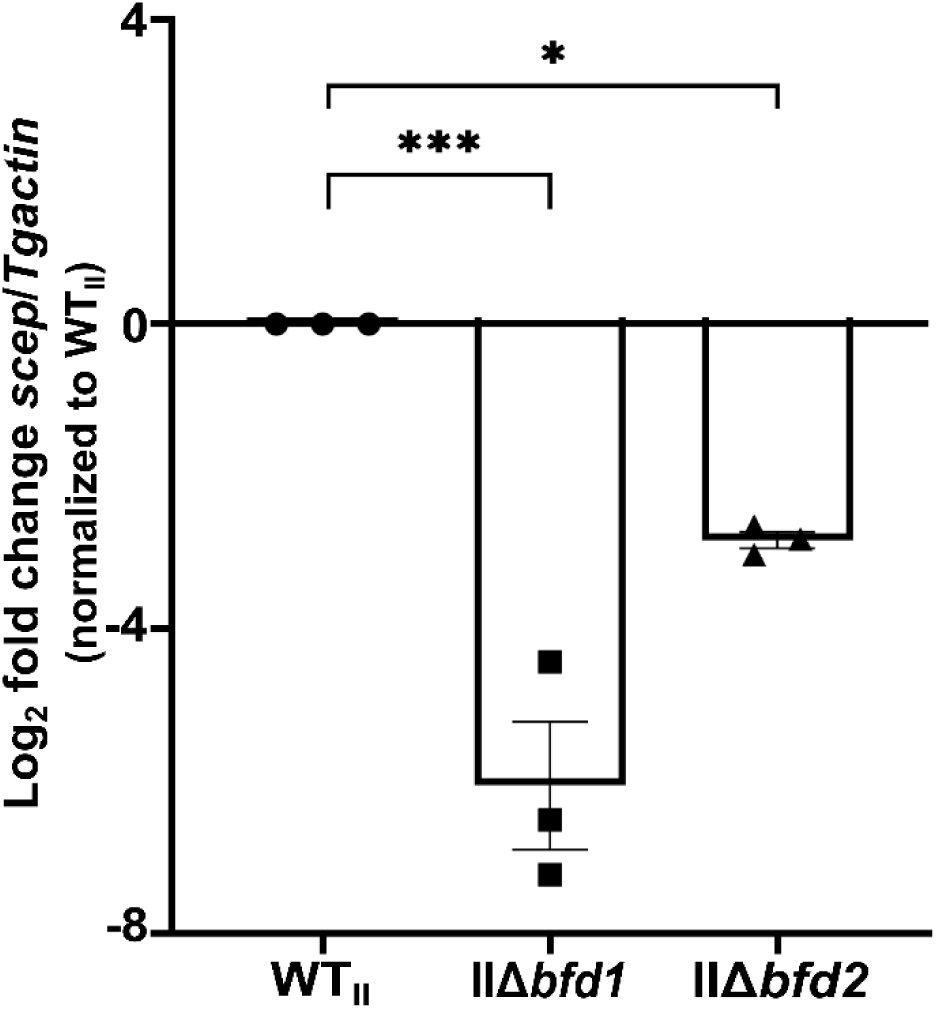
*Scep* expression is dependent on BFD1/2. Quantification of *scep* expression by qRT-PCR on RNA harvested from murine neurons infected with WT_II_, IIΔ*bfd1*, or IIΔ*bfd2* parasites for 1 dpi. *Scep* gene expression is shown as log_2_ fold change compared to the WT_II_. For each experiment and strain, *scep* expression was normalized to *TgActin* expression. Bars, mean ± SEM, Black dots = 1 experiment, N = 3 independent experiments, *p≤0.05, *** p≤0.0005, one-way ANOVA, Dunnett’s multiple comparison test compared to WT_II_.

**Figure S4.**
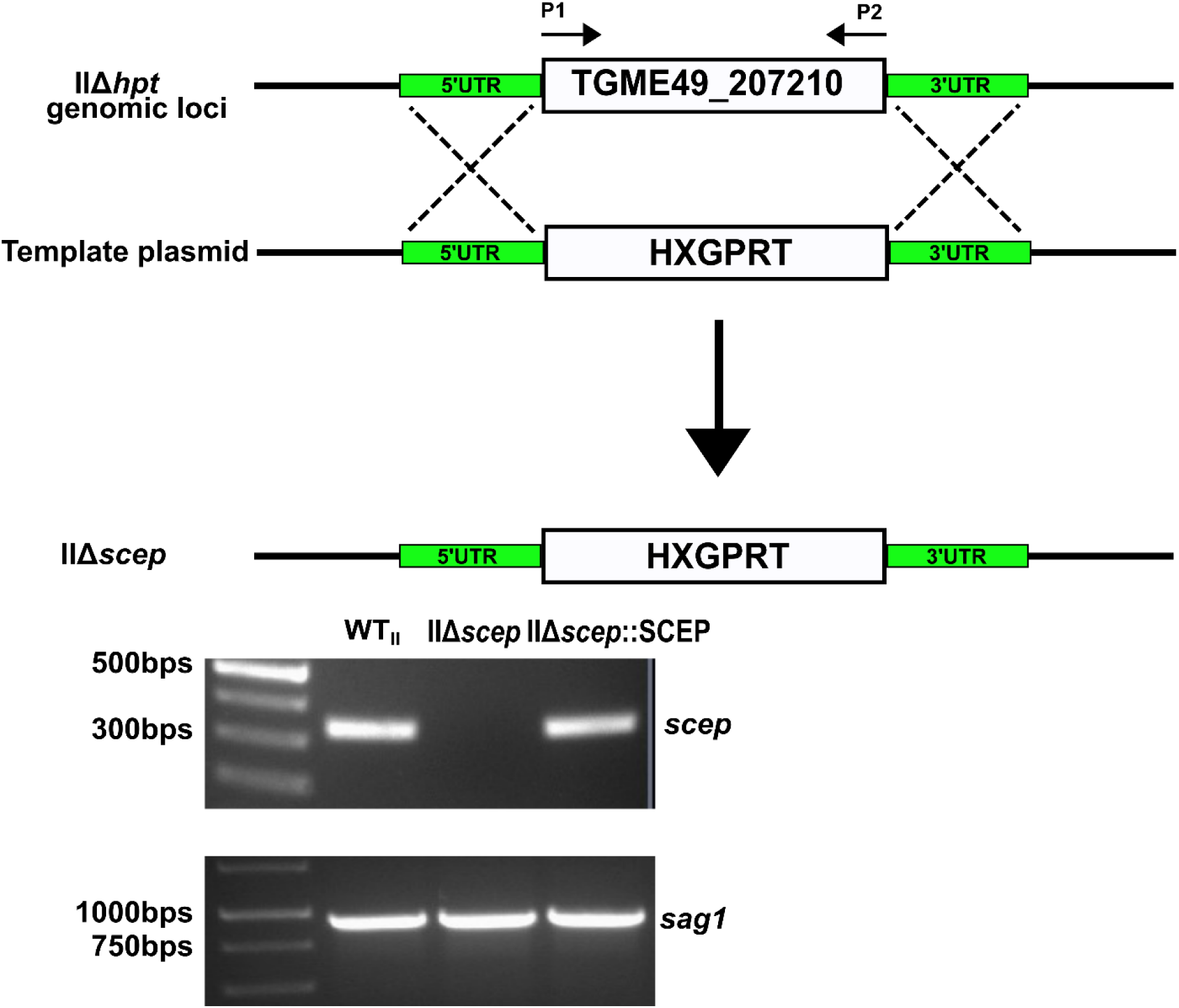
**Generation of *scep* transgenic parasites**. *Top:* Schematic of generation of scep knockout parasites and integration primers used to assess knockout and complement. *Bottom*: Image of gel showing PCR product for amplification of *scep* coding sequence in identified strains. PCR for *sag1* gene was used as a DNA control.

**Figure S5.**
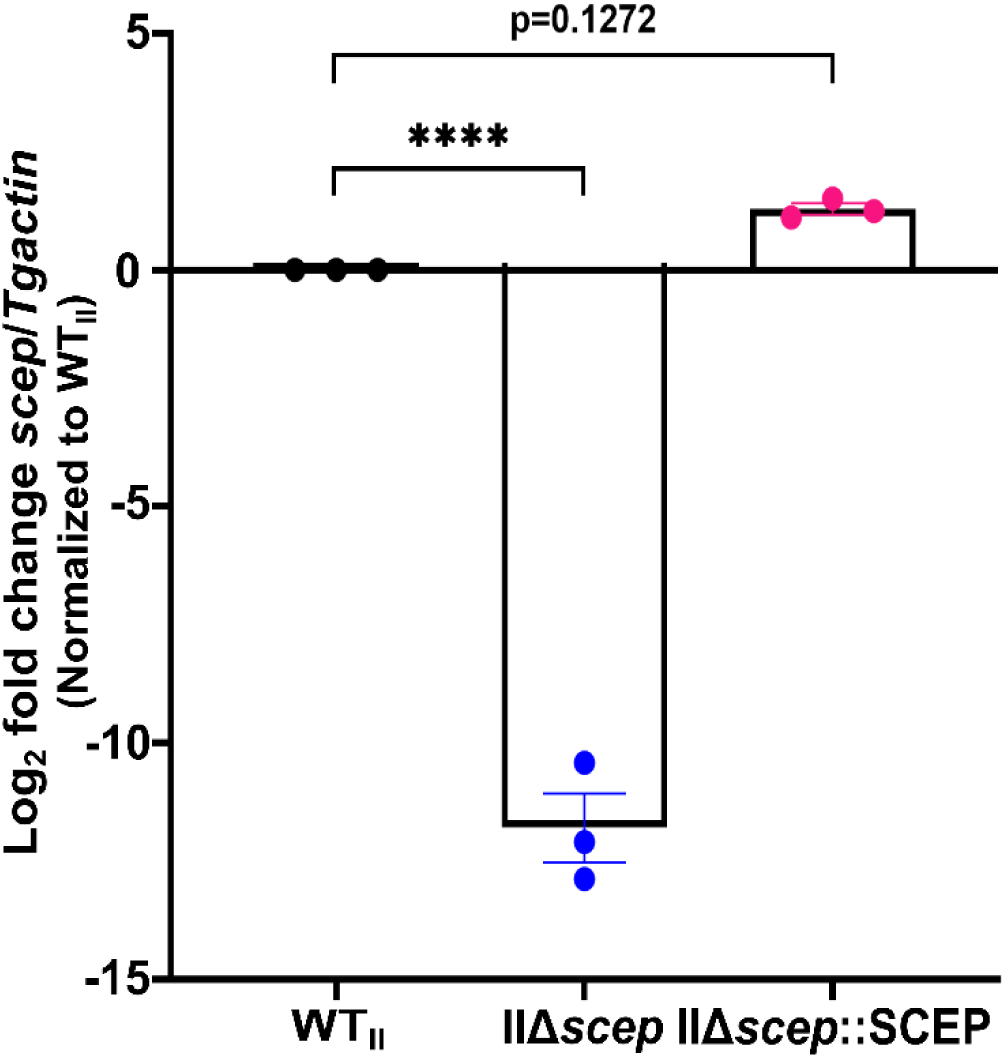
Quantification of *scep* expression in listed parasite strains. Quantification of *scep* expression by qRT-PCR on RNA harvested from murine neurons infected with WT_II_, IIΔ*scep*, or IIΔ*scep*::SCEP parasites for 3 days. *Scep* gene expression is shown as log_2_ fold change compared to the WT_II_. For each experiment and strain, *scep* expression was normalized to *TgActin* expression. Bars, mean ± SEM, Black dots = 1 experiment, N = 3 independent experiments, **** p≤0.0001, one-way ANOVA, Dunnett’s multiple comparison test compared to WT_II_.

**Figure S6:**
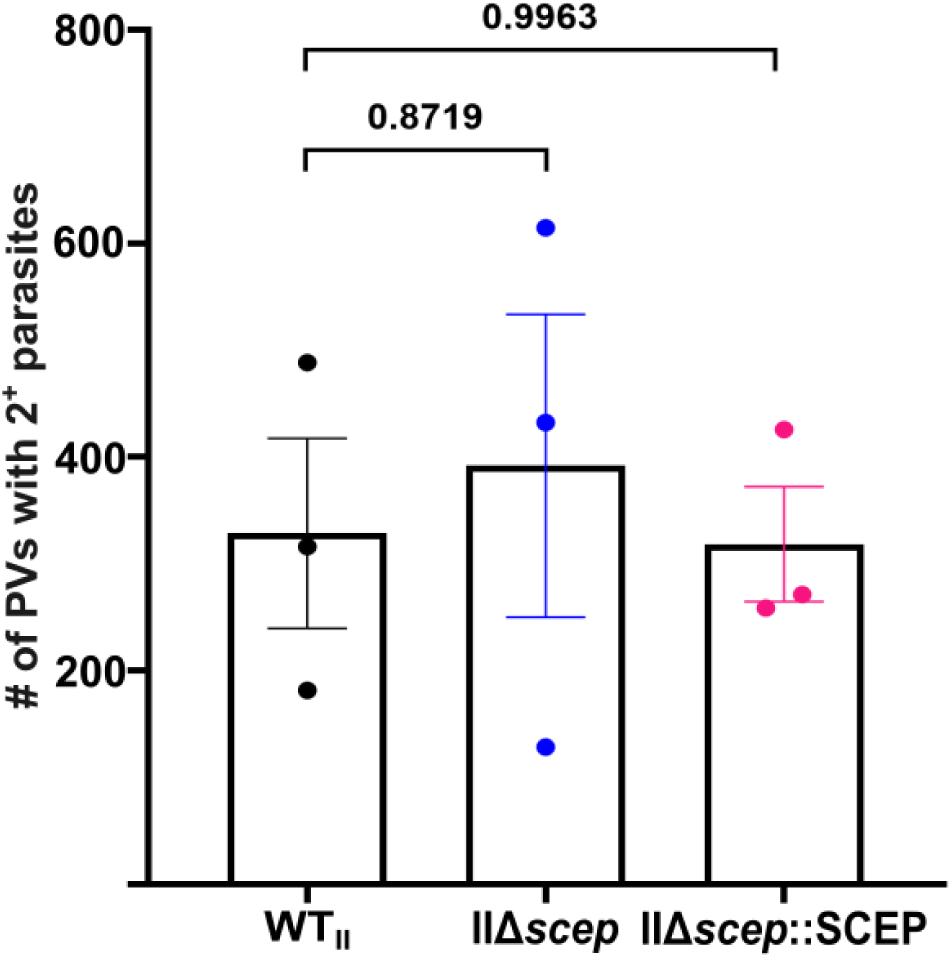
Total number of PVs in murine neurons. Quantification of the total number of PVs with 2 or more parasites at 3 dpi in murine neurons. Bars, mean ± SEM, Black dots = 1 experiment, N = 6 wells/experiment, 3 total. one-way ANOVA, Dunnett’s multiple comparison test compared to WT_II_.

**Figure S7:**
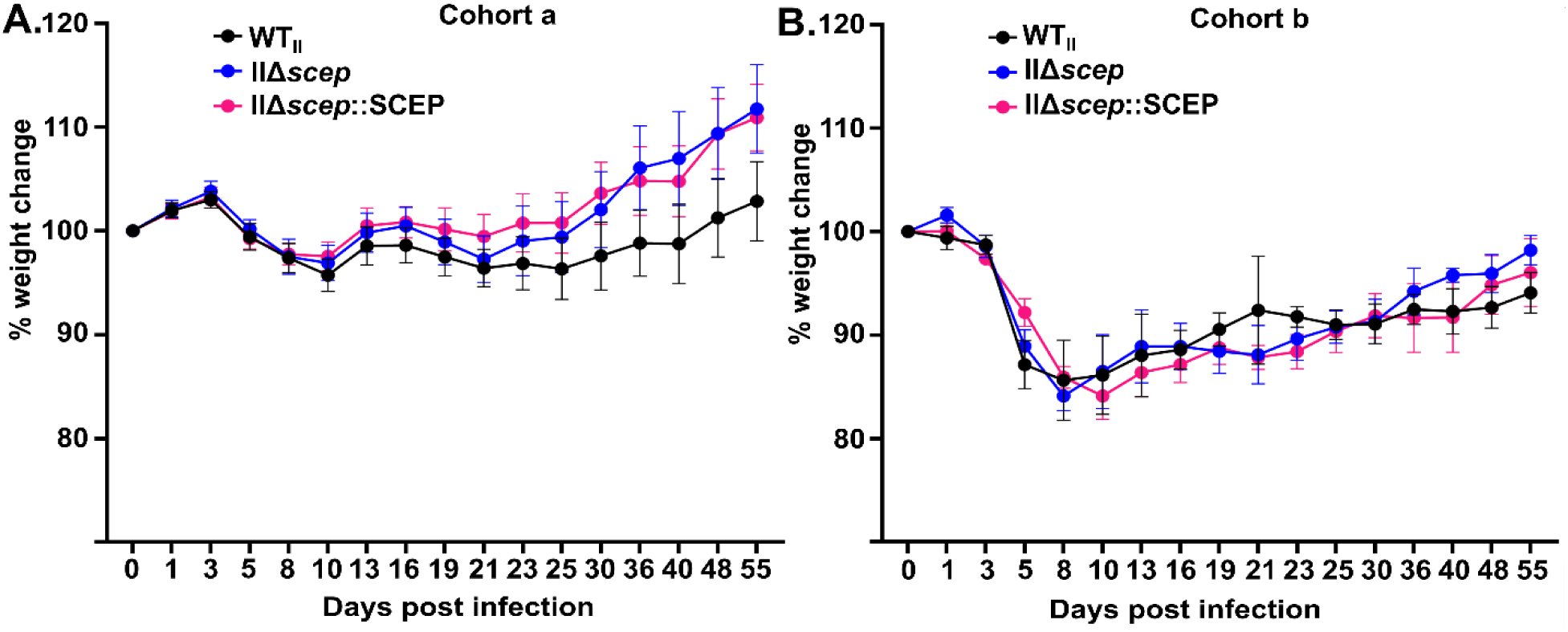
Mouse weights during infection. A, **B.** Graphs of percentage of weight lost or gained in mice infected with listed *T. gondii* strains. Dots, cohort mean +/- SEM. N= 4-7 mice per *T. gondii* strain per time point (3 or 8 wpi).

**Figure S8.**
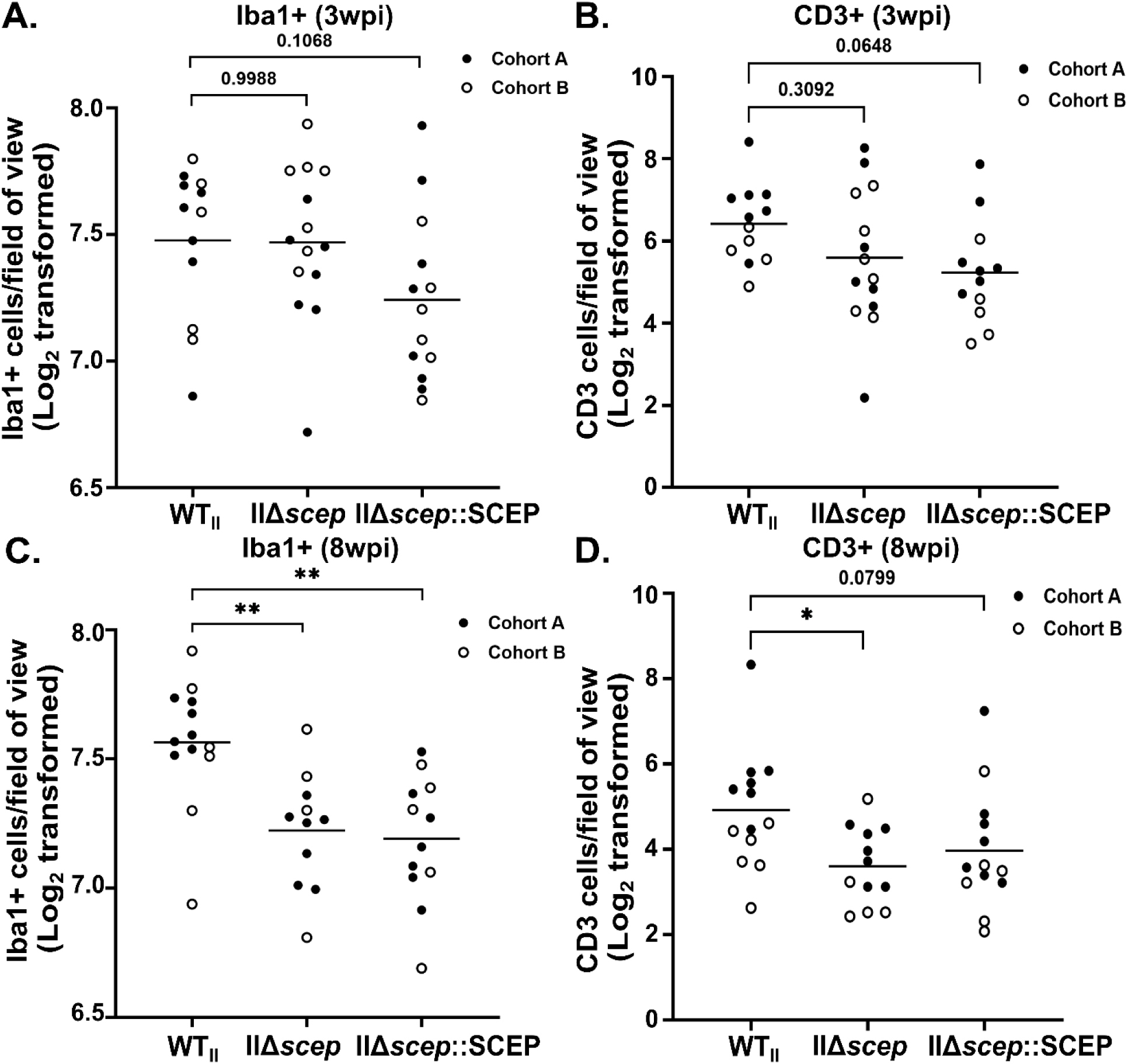
IIΔ*scep* infected mice have fewer infiltrating immune cells at 8 wpi. Macrophages/ microglia and T cells infiltration into the CNS was determined by quantitative IHC on brain sections from mice in Fig 6. **A.** Quantification of Iba1^+^ cells (macrophages/microglia) at 3 wpi. **B.** Quantification of CD3^+^ cell (T cells) at 3 wpi. **C.** As in **A** except at 8 wpi. **D.** as in B except at 8wpi. N = two mouse cohorts (open and filled circles), N = 4-7 mice per *T. gondii* strain per cohort, 12 fields of view/section, 3 sections/mouse. For each mouse, the number of cells/section was averaged to create a single point. Bars, mean of all mice. *p≤0.05, **p≤0.005, two-way ANOVA, Sidak’s multiple comparison test compared to WT_II_.

**Figure S9.**
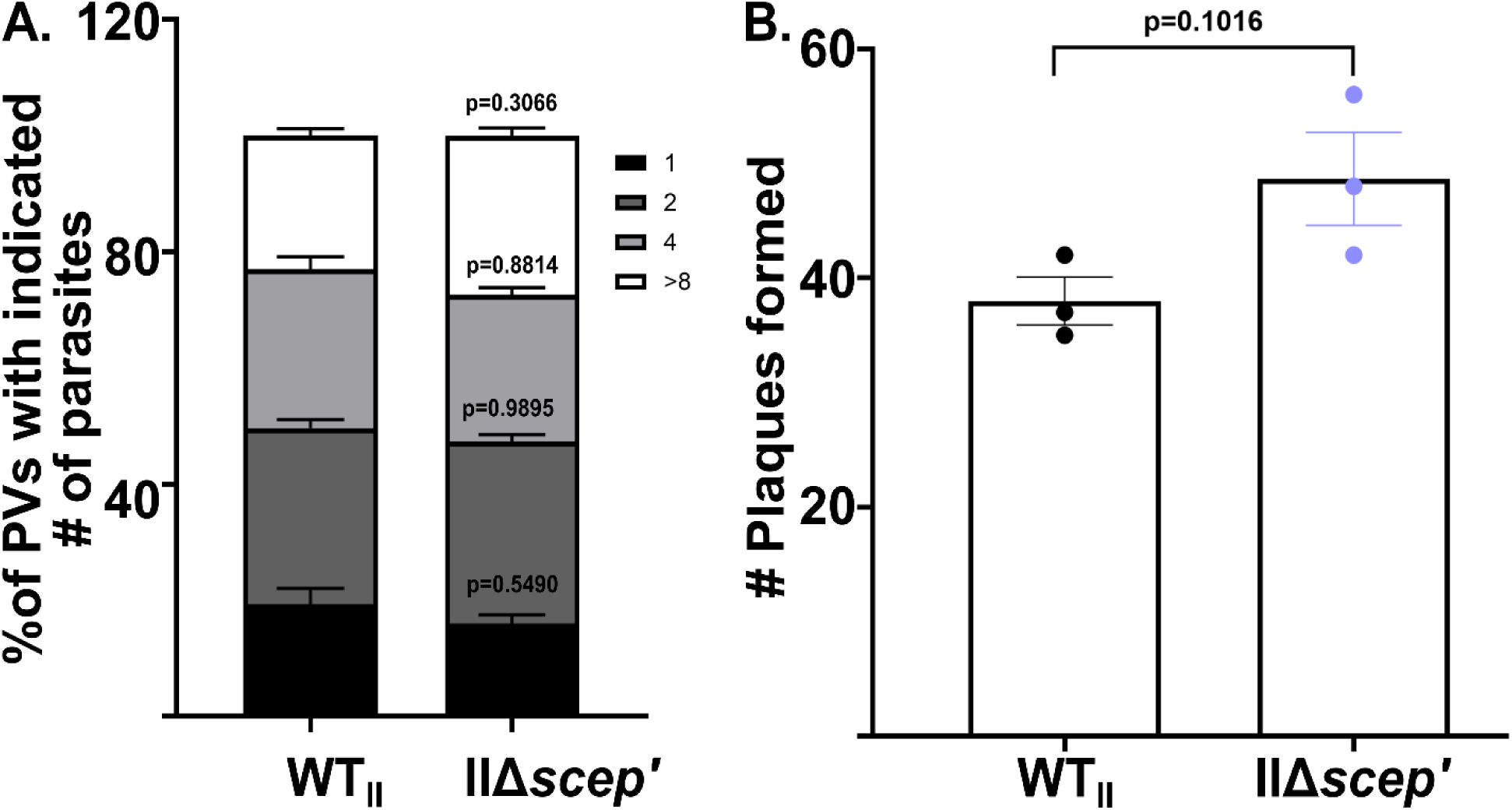
IIΔ*scep’* shows no defect in the lytic cycle. **A.** Graph of the percentage of PVs for the identified strains containing the indicated number of parasites at 1 dpi. Bars, mean ± SEM. n = 100 vacuoles/coverslip, 2 coverslips/experiment, 3 independent experiments. two-way ANOVA, Sidak’s multiple comparison test compared to WT_II_. **B.** Graph of the number of plaques for the identified strains at 10 dpi. HFFs were originally infected with 250 parasites of each strain. Each dot = 1 experiment, n = 3 independent experiments. Bars, mean ± SEM. Unpaired t-test with Welch’s correction.

**Figure S10.**
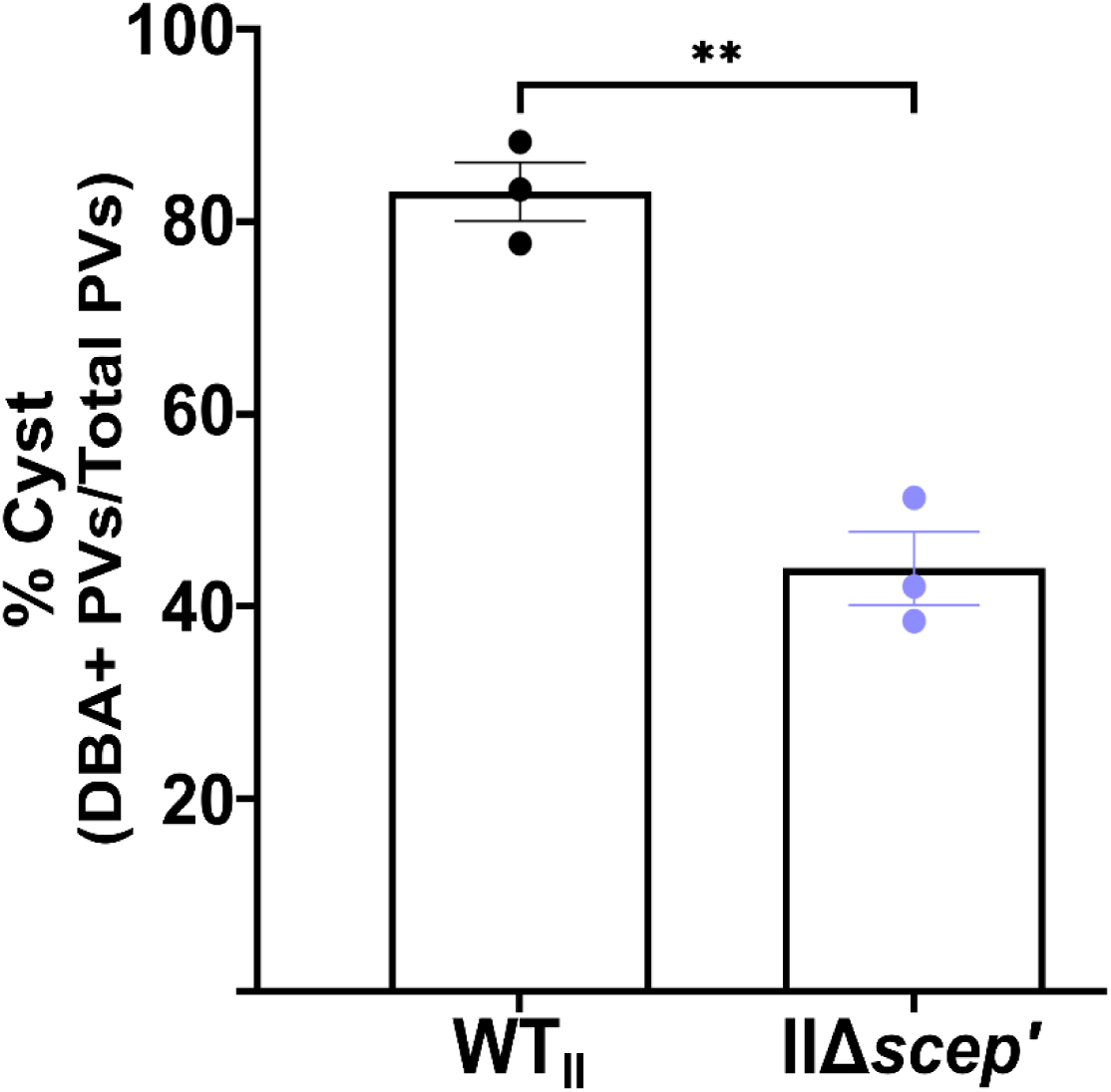
IIΔ*scep’* strain shows decreased encystment. Quantification of encystment of identified strains in alkaline stress model at 6 dpi. HFFs were infected with the identified strains and then subjected to alkaline stress. At 6 dpi, cultures were fixed, stained, and analyzed as in **Fig 1B**. Bars, mean ± SEM, N = 6 wells/experiment, 3 experiments total. **p≤0.005, unpaired t-test with Welch’s correction.

**Figure S11.**
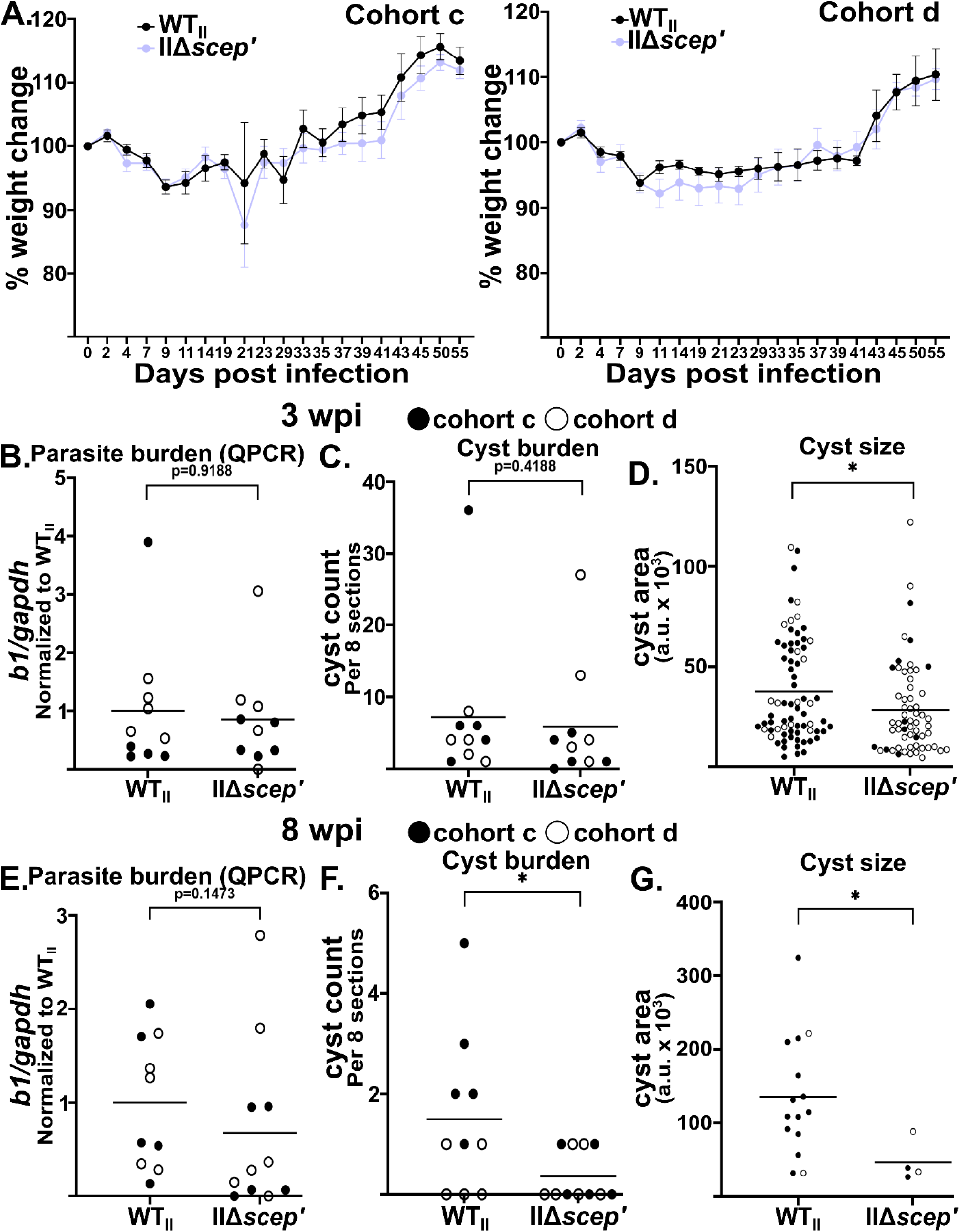
Independent *scep* knockout confirms *in vivo* cyst defects. Mice were infected with listed strains. Brains were harvested and analyzed as in Fig 6. **A.** Graphs of percentage of weight lost or gained for independent cohorts of mice infected with listed *T. gondii* strains. Dots, cohort mean +/- SEM. **B.** Quantification of *T. gondii* gene B1 by qPCR at 3 wpi. **C.** Quantification of cyst burden (*T. gondii*^+^DBA^+^) at 3 wpi. Graph shows total number of cysts per 8 sections per mouse. **D.** Quantification of the size of each cyst from **B**. **E-G.** As in **B-D**, except at 8 wpi. **B-G**, two independent mouse cohorts (open and filled circles), N = 5 mice per *T. gondii* strain per cohort. Bars, mean of all mice. *p≤0.05, Two-tailed Mann-Whitney test.

---

**Supplemental Table 1.** Differential expressed genes. Sheet 1 has a list of DEGs shown in Fig 2A. Sheet 2 lists DEGs from Fig 3A. Sheet 3 lists 63 shared and upregulated DEGs (Fig 3).

**Supplemental Table 2.**
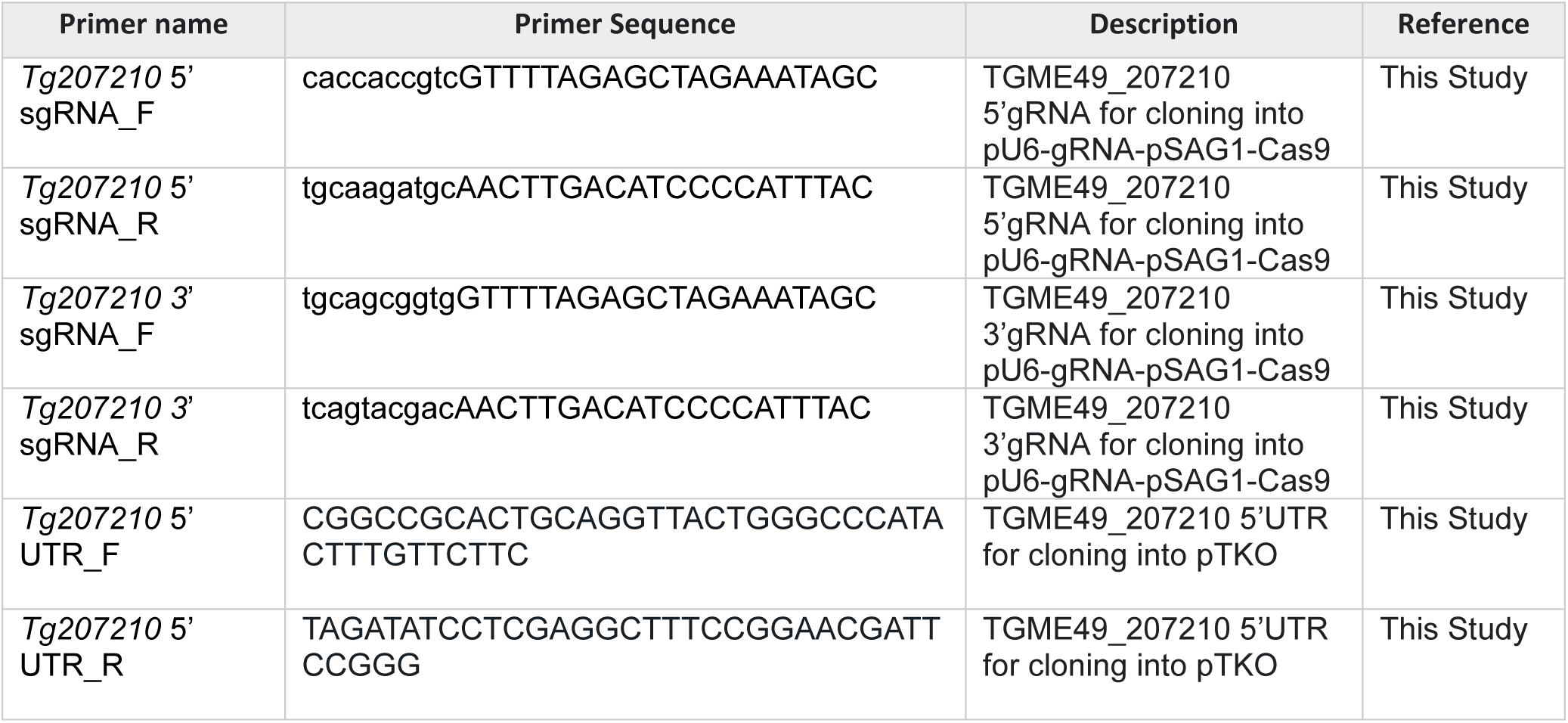
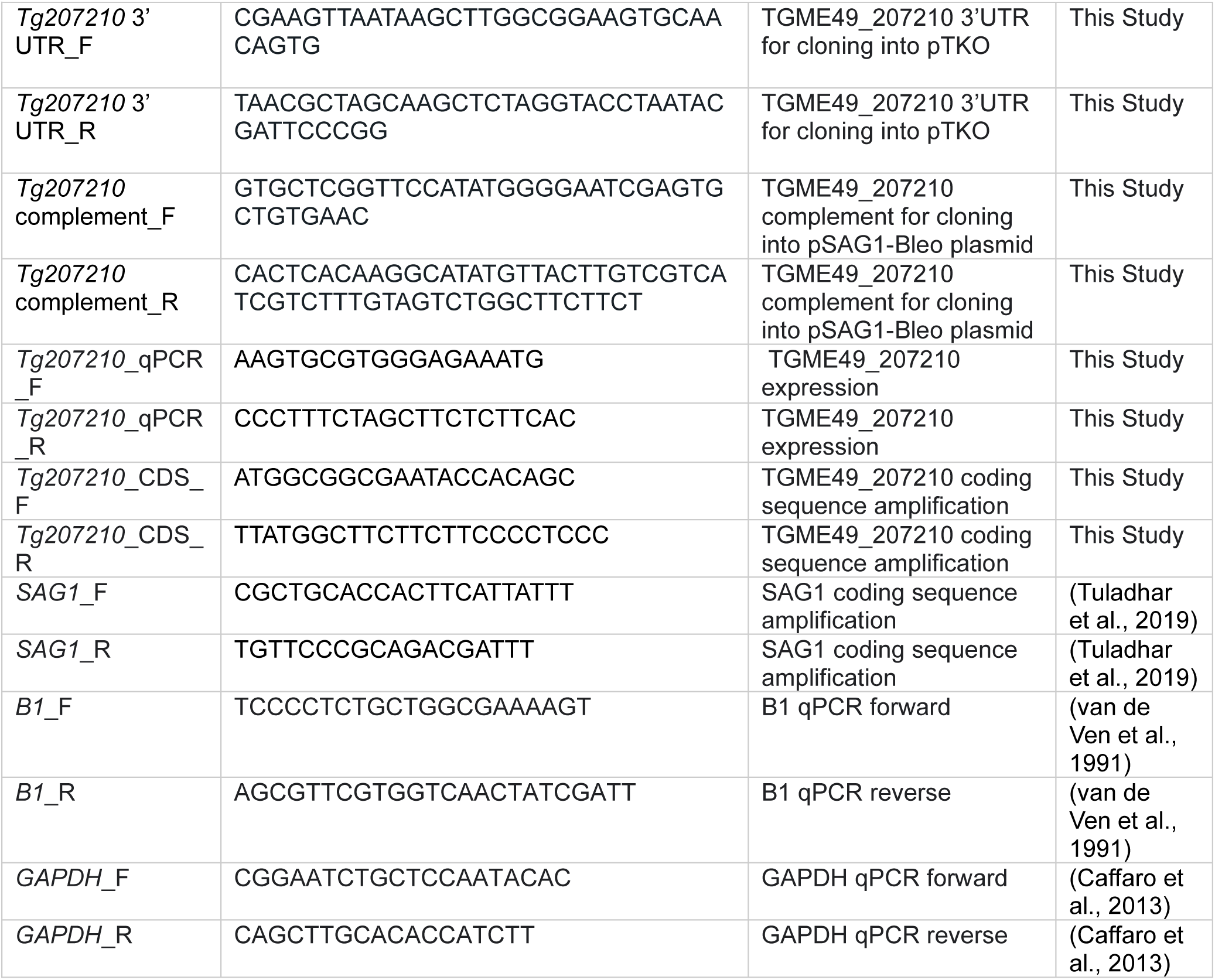
Plasmids and primers used throughout this study.

